# A computational ethology toolkit reveals fasting and recovery reorganize behavioral units of naturalistic foraging

**DOI:** 10.64898/2026.12.12.773570

**Authors:** Jared Emery, Pablo Maldonado-Catala, Cornelia Stacher Hörndli, Susan Steinwand, Josue D. Gonzalez Murcia, Riley J. Spotswood, Maibam Singh, Christopher Gregg

## Abstract

Hunger shapes foraging, but its effects are usually measured as food intake or activity, not as changes in behavioral organization. Our study recorded 94 foraging mice across five fed, fasted, and refed states. We developed a computational ethology toolkit (EthoTools) to decompose naturalistic behavior in complex environments, including TRACE-net, a geometric deep learning model that corrects pose-tracking and cuts jitter. EthoTools divided foraging into 39 modules of home-anchored round-trip excursions (strategies) and 21 sub-second motifs (movements). Here we show that metabolic state reorganizes foraging at both levels, changing which modules mice use, motif frequency, motif order and how motifs compose modules. One week after a fast, despite recovered body weight, changes persisted and refed mice scored beyond fed mice on a fasted-to-fed behavior scale. A motif-trained transformer distinguished metabolic states from random 50-second behavior windows with 88% accuracy. This turns naturalistic foraging into quantitative traits for genetic and circuit mapping.

## INTRODUCTION

How the brain organizes natural behavior remains largely uncharacterized. Neuroscience has made rapid progress by simplifying behavior using trial-based tasks that measure discrete, experimenter-defined responses such as lever presses, licks and gaze shifts. These tasks have enabled precise neural mapping and anchored modern systems neuroscience ^1–3^. The cost is that simple tasks hide most of the flexible behavior animals show in complex environments, where actions unfold spontaneously and risk and reward come from many sources ^4,5^. The challenge is to study spontaneous behavior with realistic complexity while keeping experimental control and models that researchers can interpret ^4,6–8^. Foraging is a strong test case and a proposed ethological framework for neuroscience ^9–11^. It engages neural systems for decision-making, navigation, motivation, learning, memory and homeostasis ^9–11^, and its uneven terrain, patchy resources and cost-benefit tradeoffs both constrain and create opportunities for how behavior is organized ^12,13^. Foraging studies usually score pre-specified decisions by outcomes such as time in a patch and food eaten. These measures capture how long and how much an animal forages, but not the actions and strategies it uses, which leaves the organization of foraging itself unmeasured.

Internal states such as hunger shape nearly every aspect of behavior, from which stimuli an animal attends to and how much risk it accepts to what it chooses to pursue ^14,15^. State effects are usually measured as amounts: food eaten, distance traveled, or effort spent for reward ^16,17^, and methods to infer internal state from the structure of spontaneous behavior remain limited ^14,18^. Recovery is measured just as coarsely. Animals are typically considered recovered from a fast once body weight returns, yet metabolic, hypothalamic, and feeding changes can outlast weight recovery ^19–22^. Prior studies, including our own, show that fasting alters how much and where animals forage ^23^, but whether it also changes how foraging is organized, and whether those changes outlast weight recovery and drive altered strategy, has not been examined. Answering this requires measuring the organization of the natural behavior.

Measuring that organization raises three problems. The first is tracking in complex environments. Pose-estimation tools now locate body points in video with high average accuracy ^24,25^, but rare, large errors (swapped body points, sudden jumps, and missed detections due to obscured view) persist ^26,27^, and these errors bias analyses that divide behavior into sub-second units. The second is segmentation, deciding where one unit of behavior ends and the next begins. Common approaches cluster dense regions of posture or movement data ^28,29^ or fit models that find recurring patterns over time ^18,27,30^, and each makes assumptions that can impose structure the behavior lacks or miss structure it has ^31–33^. The third is interpretation. Dividing continuous behavior into discrete units does not require each boundary to match a discrete biological mechanism. Like gridlines on a map, which need not follow mountains or rivers, units can still locate each component of a behavior and let us test how mechanisms, such as genotype or internal state, act on different components and timescales ^33,34^. Behavioral units can therefore link mechanisms to spontaneous, naturalistic behavior, especially when their boundaries are reproducible and anchored in how the animal behaves rather than in arbitrary modeling choices.

A long tradition in ethology holds that behavior is built from discrete units ordered by rules ^35–37^, and studies of birdsong and action sequences have traced such units and rules to specific neural circuits ^38–41^. The strongest evidence, however, comes from behaviors with few degrees of freedom, where options are limited by a simple environment or by the mechanics of the body, such as grooming, reaching, and song ^42–46^. Foraging is different. An animal moving through an environment with patchy resources and varied terrain faces a large, though still constrained, set of possible actions ^47,48^. Whether foraging can also be divided into reusable units, and at which timescales, is an open question. Answering this would show whether spontaneous naturalistic decisions can be broken into measurable units with the precision that simplified trial-based tasks provide, but without imposing the task.

Here we address these problems in mouse foraging. In our central-place foraging assay, mice make spontaneous round-trip excursions from a home base to sand patches containing seeds ^23,49,50^. We recorded 94 hours of behavior from 94 mice in five metabolic states: fed, fasted for 24 or 72 hours, and refed for 12 hours or one week after a 72-hour fast. We developed an ethology toolkit that includes TRACE-net, a geometric deep-learning model that corrects pose-tracking errors and addresses limitations of some current approaches ^27,51^. The toolkit divides behavior at two levels: reproducible round-trip excursions (called modules), which capture foraging strategy, and sub-second motifs, which capture movement. Selecting units by reproducibility yielded 39 excursion modules and 21 motifs. Metabolic state changed which modules mice used, how often motifs occurred, which motifs made up each module, and the order of motifs independent of their frequency. Module use predicted food intake, and a transformer (a neural network that learns from sequences) trained on motif sequences distinguished metabolic states from random 50-second windows of free behavior. One week after a 72-hour fast, with body weight recovered, refed mice did not return to fed baseline and showed a distinct behavior pattern. Internal state therefore shapes how mice organize foraging decisions, not just how much they forage. By breaking spontaneous foraging into measurable, state-regulated units scored in individual animals, this framework turns naturalistic decision-making into quantitative traits that genetic and circuit studies can map.

## RESULTS

### A framework for decomposing naturalistic foraging

We hypothesized that naturalistic mouse foraging can be decomposed into behavioral units regulated by internal state. Many animals, including rodents ^52,53^ and human hunter-gatherers ^54^, are central-place foragers ^55^ that structure foraging as excursions from a home base. We used our published central-place foraging assay ^50,53^: an arena with four sand patches connected to a home cage by a tunnel (**Fig. 1A,B**). Mice perform round-trip excursions in two 30-minute phases. In the naïve Exploration phase, seeds are on Patch 2. In the Foraging phase four hours later, the seeds are moved and buried in Patch 4, which challenges perseveration and learned patch associations (**Fig. 1C**).

**Figure 1.**
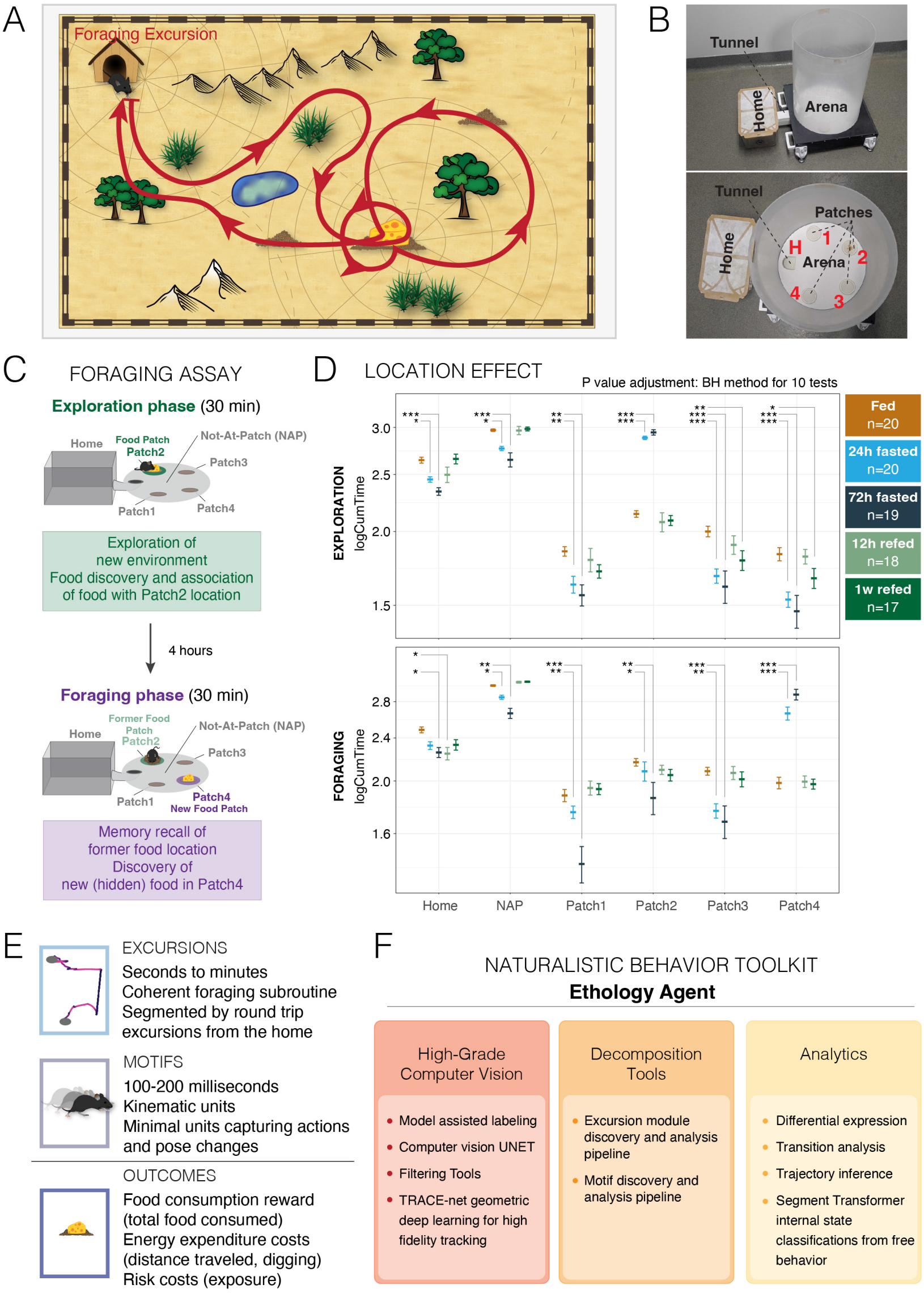
A hierarchical framework and naturalistic assay for studying foraging organization across metabolic states. **A)** Central place foraging schema: cartoon depicts a single round-trip excursion (red arrow) from a home that reflects a foraging strategy with map gridlines illustrating a decomposition framework. **B)** Lab central place foraging assay: a circular arena connected to a home cage by a tunnel. Bottom: top-down view labeling the tunnel to the home cage (H), arena, and four sand-filled patches (1-4). **C)** Experimental design: five metabolic states (fed, 24-hr and 72-hr fasted, 12-hr and 1-week refed; Males: n=8-10 per condition, Females: n=9-10 per condition) and two assay phases (Exploration and Foraging). Assay consists of an Exploration phase (30 min, naïve animal, food at Patch 2), a 4-hour inter-phase gap, and Foraging phase (30 min, memory recall of former food location and discovery of new food buried in Patch 4). **D)** Plots of mouse arena location dwell time by metabolic state (top, Exploration phase; bottom, Foraging phase). Log-cumulative time (seconds) at each of six zones (Home, Not At Patch (NAP), Patch 1–4), mean ± SEM by state (see legend). A generalized linear mixed model tested the main effect of metabolic state on zone time, with emmeans pairwise contrasts and BH-FDR correction. *BH-FDR < 0.05; **< 0.01; ***< 0.001. N = 94 mice. **E)** Foraging decomposition schema. Excursions: Round trip excursions segmented on the home base capture foraging behavioral units that reflect strategies and reproducible, stereotyped excursion types are called “modules”. Motifs: Segmented by a minimal detectable unit of movement (3 video frames, 120 milliseconds) capture stereotyped primitive movements matching motor circuit dynamics. Outcomes: Expressions of module and motif units during foraging should predict primary foraging outcomes (food reward, exploration, and costs). **F)** Summary of the naturalistic behavior analysis toolkit and agentic system developed in the study. An Ethology Agent supports our models for high-grade computer vision, decomposition workflows for excursion and motif discovery, and models for analyses of behavior structure, trajectories, and classifications of internal state from free behavior.

We tested separate cohorts of male and female C57BL/6J mice in five metabolic states (fed, 24-hour (hr) fasted, 72-hr fasted, 12-hr refed and 1-week refed), recording 94 hours of foraging video from 94 mice. Metabolic state significantly changed where mice spent time in the arena in both phases, in fasted and refed states relative to fed (**Fig. 1D**). These location effects show that state shapes where mice forage, but not how the behavior itself is organized. Answering that required the decomposition strategies we describe next.

A key modeling choice is how to divide continuous behavior into time segments. We used two timescales, each with a biologically motivated segmentation: round-trip excursions from the home base and sub-second movement motifs (**Fig. 1E**). In our assay, mice leave a familiar home cage through a tunnel and make 10–40 round-trip excursions per 30-minute trial, so each excursion is a natural unit of foraging. Over seconds to minutes, an excursion reflects strategic decisions: whether to leave home, where to search, how long to stay, what to do and when to return ^9,10^. These decisions engage valuation circuits; for example, activity in anterior cingulate and frontal cortex tracks when to leave a food patch ^11,56,57^. Excursions therefore measure foraging strategy.

Over tens to hundreds of milliseconds (ms), behavior is shaped by sensorimotor and action-selection processes, including long-latency feedback ^58^, muscle synergies ^59^, hippocampal theta sequences ^60,61^, and striatal encoding of sub-second actions ^62^. At 25 frames per second (fps), three frames (120 ms) is the shortest window that captures not only posture and speed but also changes in speed and direction, such as starting, stopping and turning, while staying within the ∼100–200 ms range of motor and neural processes. The resulting motif sequences can be modeled directly or summarized to test how metabolic state changes motif use, linking fast movement structure to internal state. Motifs therefore measure how a mouse moves to execute different excursion strategies.

We therefore built an ethology toolkit that breaks naturalistic behavior into empirically defined, stereotyped excursion and motif units (**Fig. 1F**). Below, we detail these new models and show how they reveal a foraging schema in which discrete units of behavior are selectively altered by metabolic perturbations. We evaluate how excursion and motif categories reveal state-dependent structure in response to fasting and refeeding recovery.

### Development of TRACE-net for high-fidelity keypoint tracking in naturalistic contexts

Our ethology toolkit starts with reliable animal tracking in naturalistic contexts. Current pose-estimation models track body points (keypoints) accurately on average, even when trained on small datasets ^24,25^, but good average accuracy hides rare, large errors: swapped keypoints, sudden jumps to distant locations (“teleportation”), and missed or false detections ^26,27^. Occlusion adds gaps and bad tracks, and small frame-to-frame jitter is nearly universal, partly from ambiguity in how humans label keypoints. Several of these errors stem from neural network design. Most models output a heatmap of how likely each pixel is to contain a keypoint ^24,25,63^, and take the keypoint as the heatmap’s peak, so a subtle image change can shift the peak abruptly, causing jumps and jitter. Peak height also serves as confidence, yet any fixed threshold produces false positives or false negatives. Rule-based cleaning removes some bad points but grows complicated as it covers more cases, and interpolation fills short gaps but gives unrealistic poses over long ones. Deep Imputation for Skeleton Data (DISK) ^51^, a recent advance, aligns each sequence to a single heading estimated from the keypoints. This fails when those keypoints are missing or wrong, and gives no stability once the animal turns away from that heading (Supplementary Material). These errors affect few frames, yet they distort segmentation methods that are sensitive to abrupt changes or missing data. Better behavioral segmentation therefore depends on fixing tracking at its source, without a global alignment step, rather than cleaning it afterward.

To address these errors, we developed TRACE-net (TRAjectory Correcting Equivariant network), a geometric graph model that takes the keypoint coordinate sequences produced by the vision models and corrects errors using evidence from the surrounding frames (**Fig. 2A,B**). In TRACE-net, keypoints exchange geometric information (message passing) through two-layer types: one linking nearby frames and one linking the whole frame sequence. Borrowing techniques from deep learning on molecular structures ^64–66^, where geometric symmetry is essential, TRACE-net is equivariant: its output shifts, rotates, and scales exactly with its input, so corrections do not depend on where the mouse is, which way it faces, or its apparent size. This lets TRACE-net learn body geometry and motion once and apply them across all positions in the arena.

**Figure 2.**
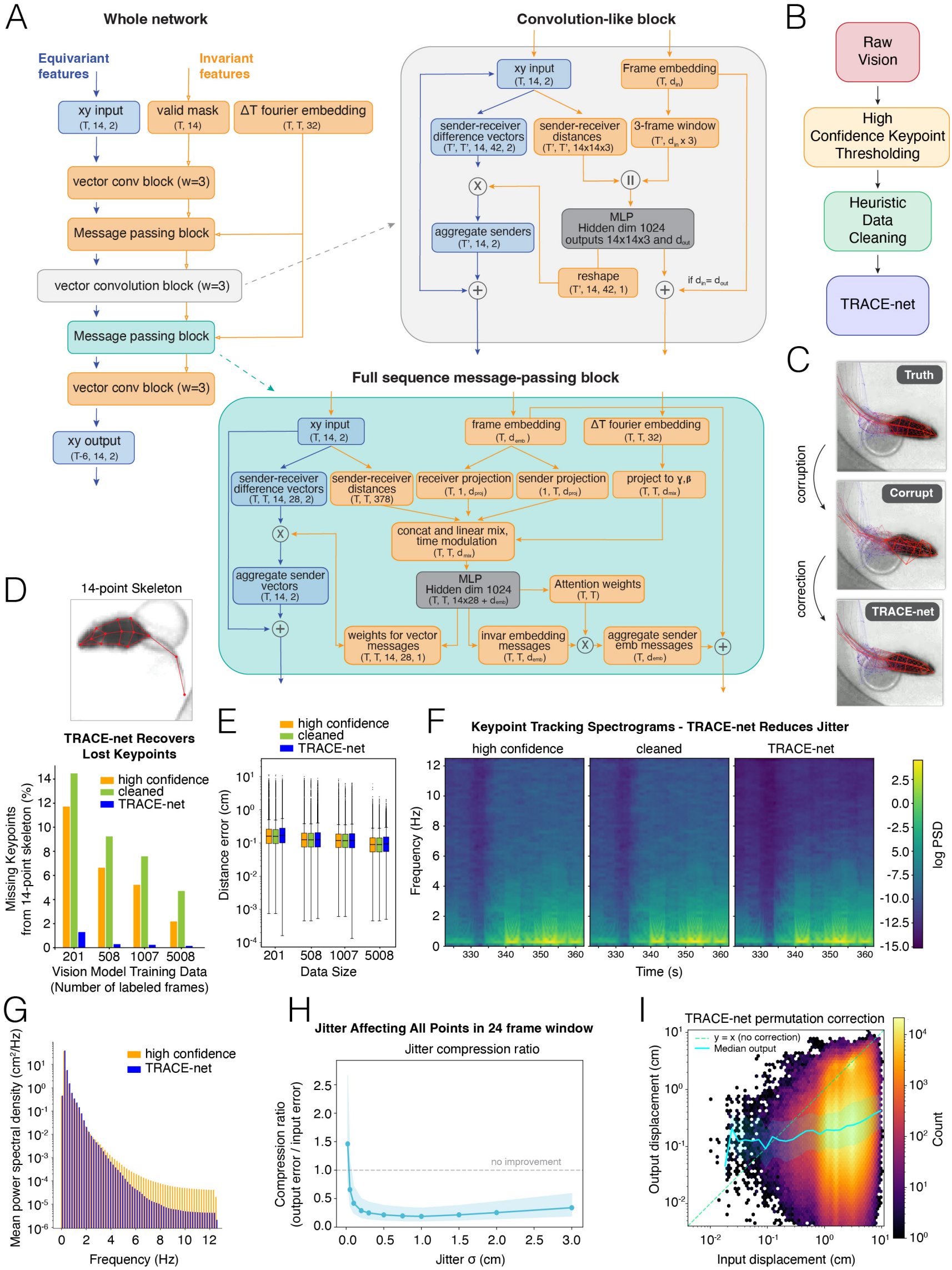
TRACE-net geometric deep learning corrects upstream keypoint tracking errors and recovers body geometry across jitter, occlusion, and deletion regimes. **A)** TRACE-net model architecture. Left branch: SE(2)-equivariant (xy) feature stream. Right branch: invariant feature stream (valid-keypoint mask, ΔT Fourier embedding). Both streams feed a recurring core of vector convolution blocks (3-frame receptive field) alternated with message-passing blocks, followed by a full-sequence attention layer and an output vector-convolution that emits corrected xy coordinates. Inset zoom panels detail the convolution-like block (sender–receiver differences and distances aggregated through a hidden-dim 1024 MLP) and the full-sequence message-passing block (adds time-modulated projection, attention weighting, aggregate sender messages). **B)** Four-stage computer vision pipeline from raw vision to TRACE-net. **C)** Representative frame triplet demonstrating TRACE-net corrected tracking. Three stacked images of the same frame: ground-truth keypoints (top), synthetically corrupted keypoints (middle), and TRACE-net-corrected output (bottom). See Movie S1. **D)** Plot shows the fraction of missing keypoints (14-point skeleton) recovered by TRACE-net following filtering of poorly tracked keypoints across upstream-model training-set sizes. Stacked bar chart: training-set size (201, 508, 1,007, 5,008 labeled frames) on the x-axis; bars indicate missing keypoints following a high-confidence keypoint raw vision filter (orange; points are deleted if their heatmap peak is smaller than 0.5), heuristically cleaned points (green; low confidence points are removed by a heuristic cleaning script), and TRACE-net-corrected output (blue; keypoint trajectories cleaned by the heuristic method are processed by TRACE-net that restores missing points). Percentages are measured against the number of baseline tracking outputs across all frames and keypoints. **E)** Boxplot shows the distance error (cm) of keypoint outputs from each processing step relative to ground-truth human labels. The TRACE-net keypoints (blue) restored after the high-confidence and heuristic cleaning steps, match the accuracy of the top quality keypoints retained after high-confidence filtering (orange) and heuristic cleaning (green). **F)** Keypoint tracking spectrograms show keypoint jitter across frames. Three side-by-side spectrograms of a representative keypoint coordinate time series: high-confidence filtered (left), heuristic cleaned (middle), TRACE-net-corrected (right). Log power spectral density (PSD) is plotted against frequency (Hz) × time. The progressive darkening left to right indicates progressive removal of high-frequency jitter after TRACE-net correction. **G)** Bar chart of frequency-binned power spectral density for high-confidence filtered (orange) versus TRACE-net-corrected (blue) keypoints. TRACE-net is systematically lower across high frequencies (>8Hz) showing reduced keypoint jitter. **H)** The jitter compression ratio is shown from a line plot of output error/input error jitter magnitude (y-axis) versus input jitter σ (x-axis; 0–3 cm). The compression ratio sits near 0.2–0.35 across most values of σ. Dashed gray line indicates no-improvement reference. Independent 2D Gaussian noise is applied on every keypoint in every frame, with σ = 0.02, 0.05, 0.1, 0.2, 0.3, 0.5, 0.75, 1, 1.5, 2 or 3 cm. All points are flagged as visible to TRACE-net. 1,000 clips per σ, which is 216,000 core keypoint-frames per σ. Compression ratio = output error/ input error displacement per keypoint-frame. The blue line is the median and the blue shaded band is the interquartile range (IQR). The ratio exceeds 1 at σ = 0.02 cm, but this is smaller than perceptible jitter and reflects the model’s smoothing behavior. **I)** The plot shows TRACE-net corrections of permuted jitter effects. Output displacement versus input displacement on log–log axes. Light green dotted line indicates no-correction reference (input magnitude would track output 1:1); Cyan solid line (median output) sits an order of magnitude below, with bulk density compressed to output < 10⁻¹ cm across input displacements up to 10¹ cm. Keypoint permutation corruptions are applied to contiguous blocks of frames. Transpositions can share points, so cycles occur. The same permutation is applied to a centered block of 1, 3, 6, 12, 18 or 24 frames, with uncorrupted frames on either side. For each number of swaps and for each size of block, 2000 corrupted clips are sampled (96k total). Input displacement equals the distance between the keypoints’ true positions and their positions after the permutation corruption. Output displacement is the distance from the true position and the output of TRACE-net on the corrupted input. The cyan line is the running median (with IQR) over log-spaced input bins; the dashed line is y = x.

Four considerations shaped TRACE-net’s design. First, long temporal context is computationally costly in video, so our vision models see only a few low-resolution frames, while keypoint coordinates give TRACE-net longer context cheaply. Second, a keypoint’s position is largely set by the surrounding keypoints over time, so TRACE-net can infer an occluded point from nearby tracks instead of a vision model being trained, with extensive labeling, to “see through” the obstruction. Third, a rule that repairs every tracking error is impractical, but an over-aggressive rule that removes suspect points is easy to write. Applied to all videos, it yields millions of accurate keypoint labels, which we corrupt synthetically to train TRACE-net at no labeling cost (Methods). Fourth, coordinates suit geometry and motion better than images. No vision architecture is exactly equivariant to translation, rotation and scaling, and heatmaps cannot easily penalize motion in real distances, which causes jitter and sudden jumps. Because TRACE-net is a continuous function of the coordinates, it resists such jumps even when some remain in its training targets (**Fig. 2C, Movie S1**). TRACE-net estimates each keypoint as its average location across the dataset, given the other visible keypoints and independent of the animal’s position, orientation and size. Although the data cover this space sparsely, the model interpolates smoothly between examples. Working from coordinates therefore gives TRACE-net longer context, cheaper error correction, and smooth, anatomically consistent tracks without new human labels, so it corrects errors and fills gaps that vision models and hand-written rules miss.

Our vision network is a U-Net similar to published methods ^25,63^, with 3D convolutions added to integrate evidence across frames. Applied to this model’s outputs (trained on 19,801 labeled images), TRACE-net produced visually accurate tracks (**Fig. 2C** and **Movie S1**). To measure performance, we applied TRACE-net to outputs from single-frame vision models built on common templates used by SLEAP ^25^ and DeepLabCut ^24^ and trained on 200, 500, 1,000 or 5,000 images (Methods), and to synthetic corruptions of high-quality tracks. Compared against held-out human labels, TRACE-net reduced missing keypoints about tenfold at every training-set size by imputing points that pruning had removed (**Fig. 2D**), with accuracy comparable to confidence-thresholded and heuristically cleaned keypoints despite including the keypoints those methods could not resolve (**Fig. 2E**). Because human labels are themselves imprecise, accuracy against them mixes network error with labeling error, so we also tested smoothness, on the physical assumption that motion is smooth. TRACE-net trajectories had about 10-fold lower power spectral density above 8 Hz (timescales shorter than ∼125 ms) than vision-model trajectories (**Fig. 2F,G**). TRACE-net therefore removes jitter at the scale of human labeling ambiguity while filling the gaps left by high-confidence heuristic pruning of keypoints.

Some tracking errors are large enough to matter but small enough to pass our cleaning steps, so they remain in TRACE-net’s training targets. TRACE-net corrects errors that resemble its synthetic training errors better than the systematic errors made by weak vision models. This is a standard out-of-distribution issue, owing to the difficulty of accurately simulating systematic errors, but can be exacerbated somewhat by tracking errors occasionally slipping through the heuristic cleaning into the training targets for TRACE-net. To measure what the architecture can correct when the true track is known, we added synthetic corruptions to high-quality tracks. TRACE-net corrected (1) random jitter (**Fig. 2H**); (2) large, isolated displacements, correcting displacements >1 cm by a factor of two to four (**Fig. S1A**); (3) keypoint identity swaps (permutations), resolving 90 percent of points when up to half were permuted, even when swaps persisted for many frames (**Fig. 2I** and **S1B,C**); and (4) isolated deletions and large spatial and temporal gaps, recovering keypoints within 0.5 cm when more than half were deleted (**Fig. S1D,E**). TRACE-net therefore enforces consistent body geometry and uses both spatial and temporal context. Unlike DISK, which fills only keypoints flagged as missing ^51^, TRACE-net also finds and corrects wrong keypoints without being told which ones are in error. Because equivariance is built into the architecture, its corrections hold at any position or heading without requiring data augmentation or vast datasets to cover those sources of variance. TRACE-net therefore makes naturalistic behavior analysis at sub-second timescales reliable, and we applied it to our 94-mouse foraging dataset for the decomposition steps that follow.

### Foraging excursions cluster into subtypes that show differential regulation by metabolic state

We began with an analysis of round-trip foraging excursions. Building on our TRACE-net tracking solution and previous work ^23,53^, the DeepFeats platform in our toolkit segmented the foraging behavior into home-anchored round-trip excursions, computing a high-dimensional feature vector for each, and classifying excursions into subtypes using hierarchical clustering (procedure in Methods; **Fig. S2A–C**). In this dataset, mice performed 5784 round trips from the home, varying in length from seconds to several minutes. Clustering identified 71 subtypes, 39 of which passed a custom inter-partition reproducibility test (permutation test, FDR < 0.1) and are called “foraging modules” (**Fig. 3A-B**). The remaining 32 clusters are less distinctly stereotyped and potentially more spurious in their precise boundaries and are classified as non-modular. PHATE embedding colored by module identity showed modules occupying distinct regions of excursion space (**Fig. 3C, Movie S3**).

**Figure 3.**
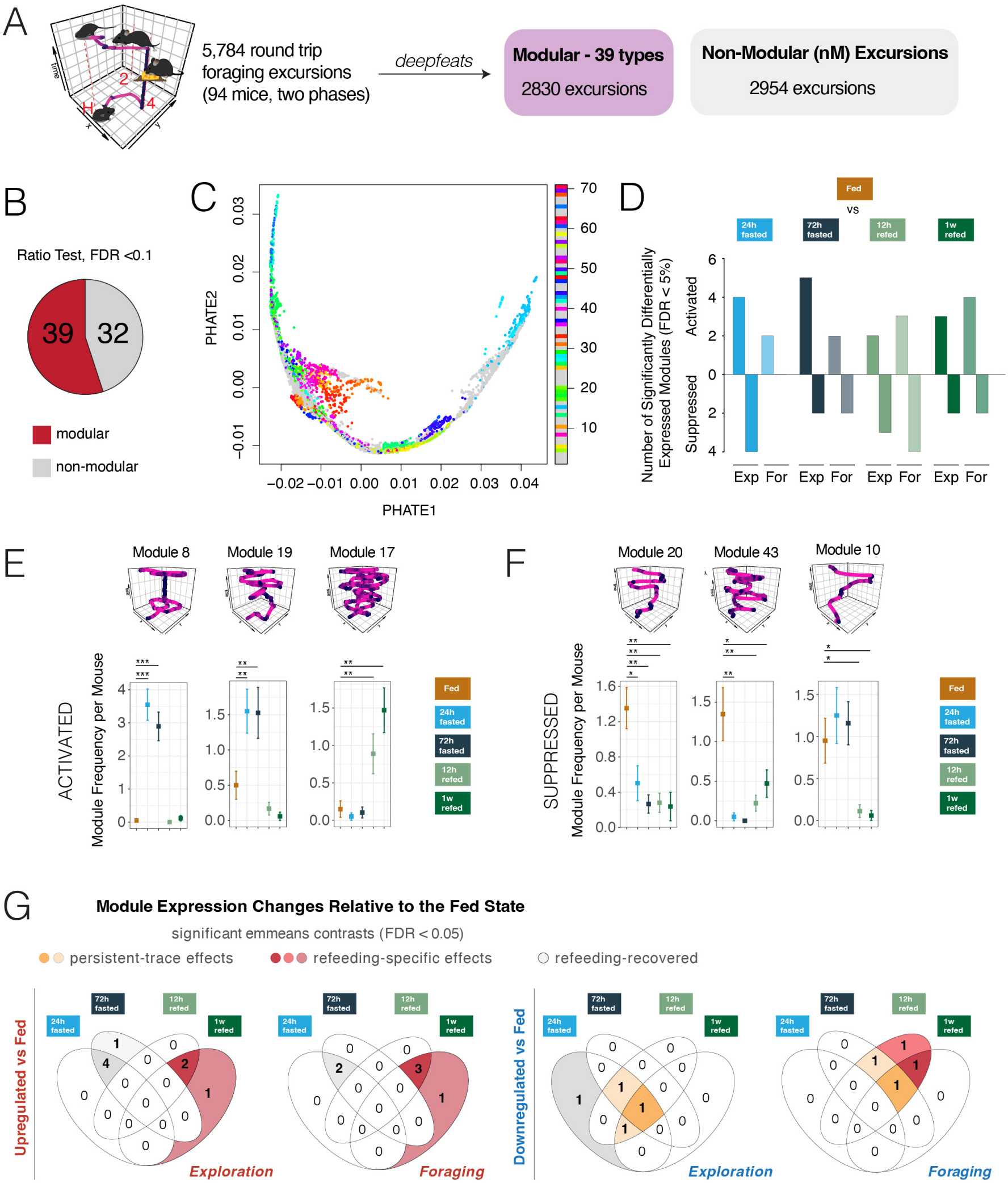
Foraging excursion modules are regulated by metabolic state and reveal three regulated foraging module archetypes after fasting. **A)** Diagram of a foraging excursion example and summary of excursion module analysis. A total of 5,784 excursions from 94 mice across both phases were collected and analyzed in DeepFeats. Clustering resulted in 39 significant reproducible modules detected from 2830 excursions (FDR < 0.1) and 2954 excursions classified as non-modular (nM). See Fig. S2. **B)** Number of excursion clusters categorized as modular versus non-modular (Permutation Ratio Test; FDR < 0.1). **C)** PHATE embedding of all individual excursions from all mice colored by module membership. Grey excursions are non-modular. The data shows that excursions in the same module cluster well. **D)** Number of significant differentially expressed modules compared to the Fed state (generalized linear model with emmeans post-testing; FDR < 5%). Bar graphs show number of activated (up) and suppressed (down) modules for the Exploration and Foraging phases. **E and F)** Examples of activated (top) and suppressed (bottom) modules with representative module plot. Whisker plots show module frequency with error bars (s.e.m.) across all metabolic states for: (E) fasting activated (Modules 8,19) and refeeding activated (Module 17) modules; (F) modules with reduced expression during fasting and refeeding (Module 20, 43) or specifically during refeeding (Module 10). Asterisks denote emmeans pairwise contrasts with BH-FDR correction. *FDR <0.05, **<0.01, ***<0.001. Error bars: S.E.M. **G)** Three-class recovery-related effects on module expression. Four Venn diagrams show: (1) significant upregulated modules with increased expression versus Fed (red text; FDR < 0.05) and (2) downregulated modules versus Fed (blue text) for the Exploration and Foraging phases. The comparison across states reveals (1) persistent-trace effects that arise during fasting and per1sist during refeeding (orange shading), (2) refeeding-specific changes (red shading), and (3) refeeding-recovered modules that are affected by fasting but return to fed baseline during refeeding (grey shading).

To test how metabolic state regulates the module vocabulary, we fit a negative-binomial generalized linear model (GLM) to module counts (Methods). The State × Module interaction was highly significant in both phases (Foraging: LR = 807.9, df = 156, p < 2 × 10⁻¹⁶; Exploration: LR = 930.0, df = 156, p < 2 × 10⁻¹⁶; **Fig. S3A–B**). Twelve of 39 modules showed at least one significant state contrast in Exploration and 10 of 39 in Foraging (**Fig. 3D**). Four modules (mod-17, −18, −37 and −47) and the non-modular class were affected in both phases, and the rest were phase-specific. Some modules were activated by fasting (Exploration mod-8, −19, −40, −53, −62; Foraging mod-25, −33), some by refeeding (e.g., Exploration mod-15, −17, −18; Foraging mod-17, −18, −26, −42), and others were suppressed in each phase and state (**Fig. S3A,B**). Fig. 3E,F shows the movement patterns and expression of representative activated and suppressed modules. Thirteen of 39 modules appeared only in a subset of states, while the other 24 were expressed in all five states and regulated by frequency (**Fig. S3C**). Metabolic state can therefore switch specific excursion strategies on or off, and both fasting and refeeding recruit distinct strategies compared to fed mice.

Recovery from fasting fell into three classes. One week of unrestricted food after a 72-hour fast restores body weight (**Fig. S3D**), but module expression did not fully return to the fed baseline. Comparing 1-week refed mice with both fed and acutely fasted mice sorted the regulated modules into three classes (**Fig. 3G**). Persistent-trace modules kept their fasting-induced changes despite weight recovery (Exploration mod-20, −43, −47; **Fig. 3F and S3A**). Refeeding-specific modules changed in 1-week refed mice but not with acute fasting, showing foraging patterns absent from both fasted and fed states (Exploration mod-15, −17, −18; Foraging mod-10, −17, −18, −26, −42; **Fig. 3E,F** and **S3A,B**). Recovered modules had significant acute-fasting effects that no longer differed from fed levels after one week of refeeding (Exploration mod-8, −19, −37, −62; Foraging mod-25, -33; **Fig. 3E and S3A,B**). These three classes give tractable behavioral units for studying how decisions recover, or fail to recover, after a metabolic challenge.

### Identification of foraging movement motifs

Next, we defined foraging motifs at the timescale of sensorimotor and action-selection processes (hundreds of milliseconds) ^58–60,62^, using TRACE-net-corrected tracks. We tested two window lengths, 120 ms (3 frames) and 360 ms (9 frames). Each window was described by the pairwise distances between 12 keypoints (two tail points excluded) within and across its frames (**Fig. 4A**). These features do not change with the animal’s position, heading, body size or left-right reflection (Methods), so a movement counts as the same motif anywhere in the arena, and a leftward dart and its mirror image count as one motif. We reduced the ∼7 million 120-ms feature vectors with principal component analysis (PCA) and grouped them by k-means clustering, choosing the number of clusters (k) by how consistently independent random splits of the data were clustered (**Fig. 4A,B**; Methods). This stability, measured with the Adjusted Rand Index (ARI), peaked prominently at k = 21 for 120-ms windows and k = 25 for 360-ms windows. Because both lengths gave a similar number of clusters, we used the finer 120-ms window and its 21 motifs for all further analyses. These motifs correspond to darting motions, walking gaits and static poses (**Fig. 4C and S4**). They do not cover every movement a mouse can make, but they index the basic movements our foraging assay affords. The 21 motifs therefore give a shared movement vocabulary for testing how metabolic state changes the way mice carry out each foraging strategy.

**Figure 4.**
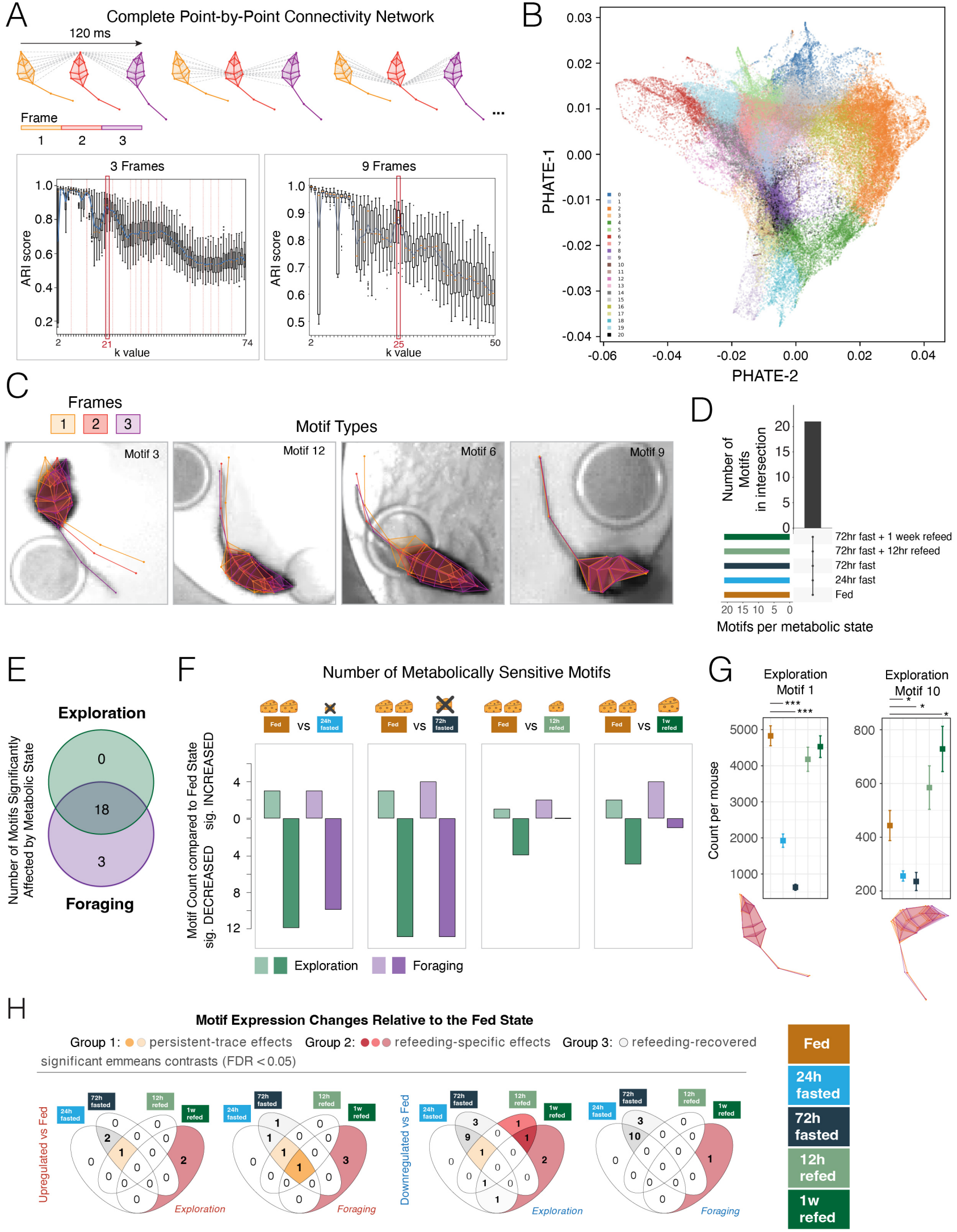
Identification of 21 primitive kinematic foraging motifs, organized into three regulation archetypes by metabolic state. **A)** Motif feature construction and k-means stability analysis to define motifs. Top: 14-landmark mouse skeleton with all pairwise distances computed across a 120-ms (or 360-ms) window, yielding a translation-, rotation-, scale-, and reflection-invariant feature vector for k-means clustering to define motif types. Bottom: Adjusted-Rand-Index stability versus k for two window sizes for motif discovery (3 video frames (120-ms movement) and 9 video frames (360-ms movement). The 3-frame window shows a sharp, reproducible stability peak at k = 21 motif types (red bar). The 9-frame window peaks at k ≈ 25 motif types, showing a similar motif number despite a longer duration. **B)** PHATE embedding of ∼7 million 120-ms motif feature vectors colored by k-means cluster identity (legend: 21 colors for 21 motif types). Clusters occupy spatially distinct regions. 3-D rotating version shown in Movie S2. **C)** Four representative motif examples. Each overlay shows three successive pose frames (yellow / red / purple) superimposed on a top-down mouse silhouette. Labeled examples: Motif-3 (sitting turn), Motif-12 (turning), Motif-6 (running), Motif-9 (rearing). See Figure S4 for the complete atlas of 21 motifs. **D)** Upset plot showing Motif usage for each metabolic state. All motifs are expressed in each of the 5 states, unlike modules which show metabolic state gating. **E)** Venn diagram showing the number of motifs that show significant changes to expression frequency as a function of metabolic state (generalized linear model with emmeans post-test; FDR <0.05). **F)** Bar graph showing number of motifs that show a significant increase (up) or decrease (down) compared to the Fed state for each metabolic state and phase (FDR <5%). **G)** Examples of significant metabolic state dependent changes to motif expression (Exploration phase: Motif-1, Motif-10). *BH-FDR <0.05, ***<0.001. Error bars: S.E.M. **H)** Three-class recovery-related effects observed at the motif level. Four Venn diagrams show: (1) upregulated motifs with significant expression increases versus Fed (red text; FDR < 0.05) and (2) downregulated motifs versus Fed (blue text) for the Exploration and Foraging phases. The comparison across states reveals (1) persistent-trace effects that arise during fasting and persist during refeeding (orange shading), (2) refeeding-specific changes (red shading), and (3) refeeding-recovered modules that are affected by fasting but return to fed baseline during refeeding (grey shading).

All motifs were expressed in all metabolic states; thus, unlike modules, none showed state-specific gating (**Fig. 4D**). To test how metabolic state regulates motif expression, we tallied motif counts across mice and fit negative-binomial generalized linear mixed models. In the Exploration phase, 18 motifs showed significant state-dependent expression; all 21 did so in the Foraging phase, including 3 that were uniquely affected in that phase (**Fig. 4E–G**). Fasting suppressed specific motifs relative to the fed baseline: at a 72-hr fast, 12–13 motifs were down-regulated versus 3–4 up-regulated in each phase, consistent with a constrained movement repertoire under energetic stress. Refeeding largely reversed this (e.g., motif-1), indicating rapid recovery of the vocabulary, but significant effects persisted for select motifs up to one week after a single fast (e.g., motif-10) (**Fig. 4G**).

We found that the three-class behavioral framework we observed at the module level during refeeding recovery, also appears at the motif level. Our analysis identified persistent-trace effects on motifs, detected as changes caused by fasting that persist after refeeding; refeeding-specific effects, in which motifs change expression specifically in refed mice; and recovered motifs, whose acute fasting effects return to fed baseline during refeeding (**Fig. 4H**). Thus, prior metabolic experience produces lasting changes in the foraging motif vocabulary and recovery shapes motif expression.

Motif expression can vary by arena location because features such as food patches afford different movements; a mouse eating at a patch, for example, spends long periods in a static eating pose. State-dependent shifts in where mice spend time could therefore confound the apparent regulation of motifs. To control for this, we tested state effects on motif expression separately within five arena zones (patches 1–4 and the tunnel) for each phase (**Fig. 5A**). State effects remained significant in 90 of 105 motif × zone combinations in the Exploration phase and 92 of 105 in the Foraging phase (**Fig. 5B–C**), so motif regulation is not explained by fasting-induced changes in patch dwell time. The regulated motifs also differed across locations (**Fig. 5D**). Motif-18, non-significant in the overall Foraging-phase test, was significant in the tunnel and a subset of patches (**Fig. 5B–D**). Metabolic state therefore regulates movements in a location-specific way that overall counts can mask.

**Figure 5.**
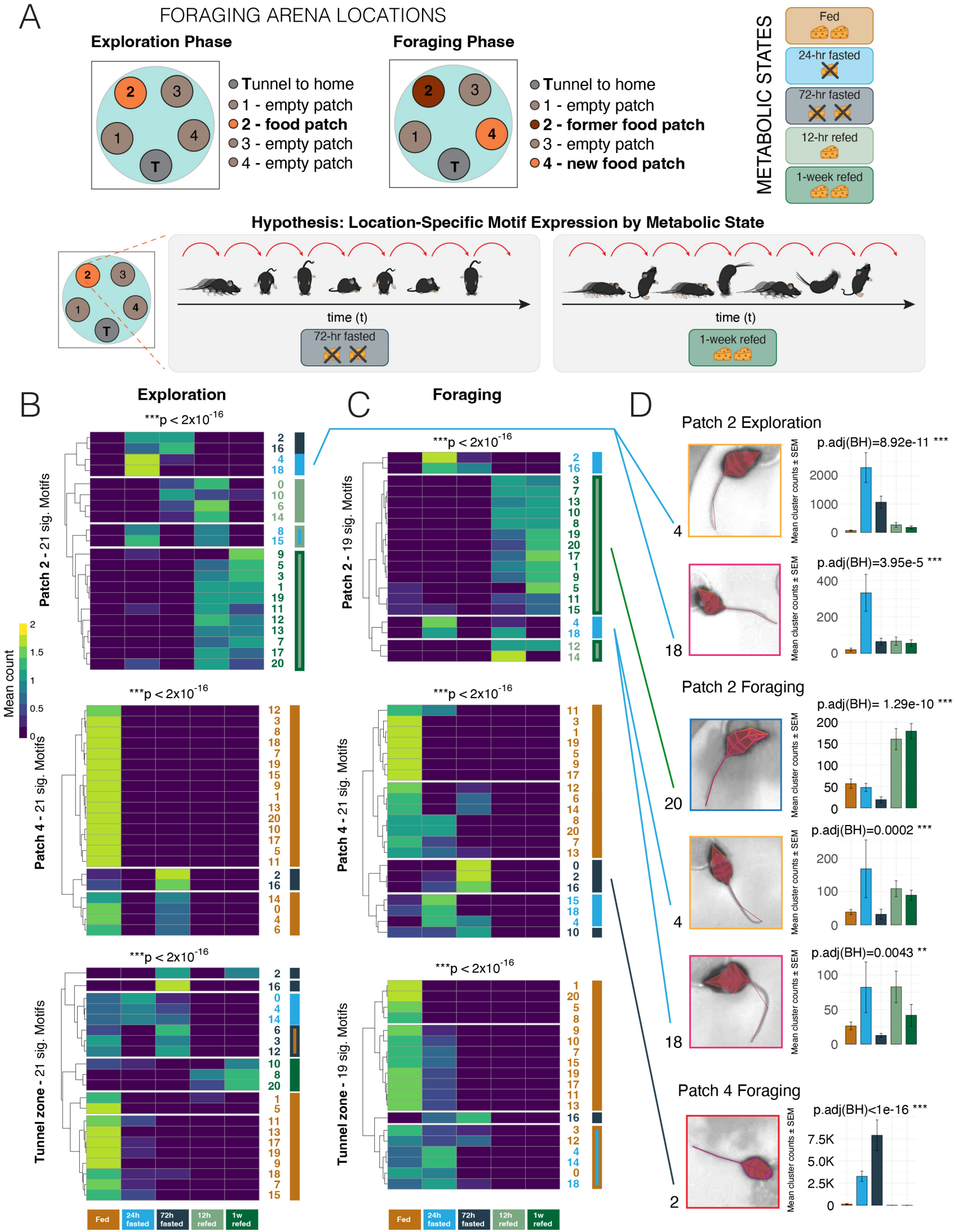
Metabolic state regulates motif expression within defined environmental locations, resolving context-gated regulation and affordance responses. **A)** Schematic of foraging arena for the Exploration and Foraging phases (top). Summary of the hypothesis that mice in different metabolic states express different motif sequences in defined location and phase contexts (e.g., patch 2 during the Exploration phase). **B, C)** Location-stratified motif expression heatmaps for Patch 2, Patch 4, and the home Tunnel zone for the Exploration (B) and Foraging (C) phase. Rows: motifs with significant location x metabolic state effect (GLMM omnibus test p-values shown above; motif-by-motif GLM tests are BH corrected for multiple testing (FDR < 0.05); unsupervised hierarchical row clustering; columns: metabolic states. Color scale shows row normalized mean motif count at location computed from all male and female mice in the cohort. **D)** Examples of motifs with significant location x metabolic state effects with motif image and bar graph showing mean motif expression count and GLMM BH-adjusted p-values. Error bars: S.E.M.

### Fasting and Refeeding Change the Order of Motifs

Excursion modules reflect foraging strategies, while motifs reflect movement patterns. To test whether motif and module sequences follow set rules during spontaneous foraging, we calculated first-order transition probabilities between consecutive motifs and between consecutive modules. Transitions pooled across metabolic states were highly non-random for both. The joint entropy of their transition probability matrices (a measure of how evenly transitions are spread) was significantly lower than in shuffled sequences that preserve how often each behavioral unit is used (**Fig. 6A,B**; permutation test: p < 0.001; Methods). Broken out by phase and metabolic state, motif transitions were significantly non-random in all ten combinations (**Fig. S5A**) and module transitions in four of ten (**Fig. S5B**). Both movements and strategies therefore follow ordering rules, such that what a mouse does next depends on what it just did.

**Figure 6.**
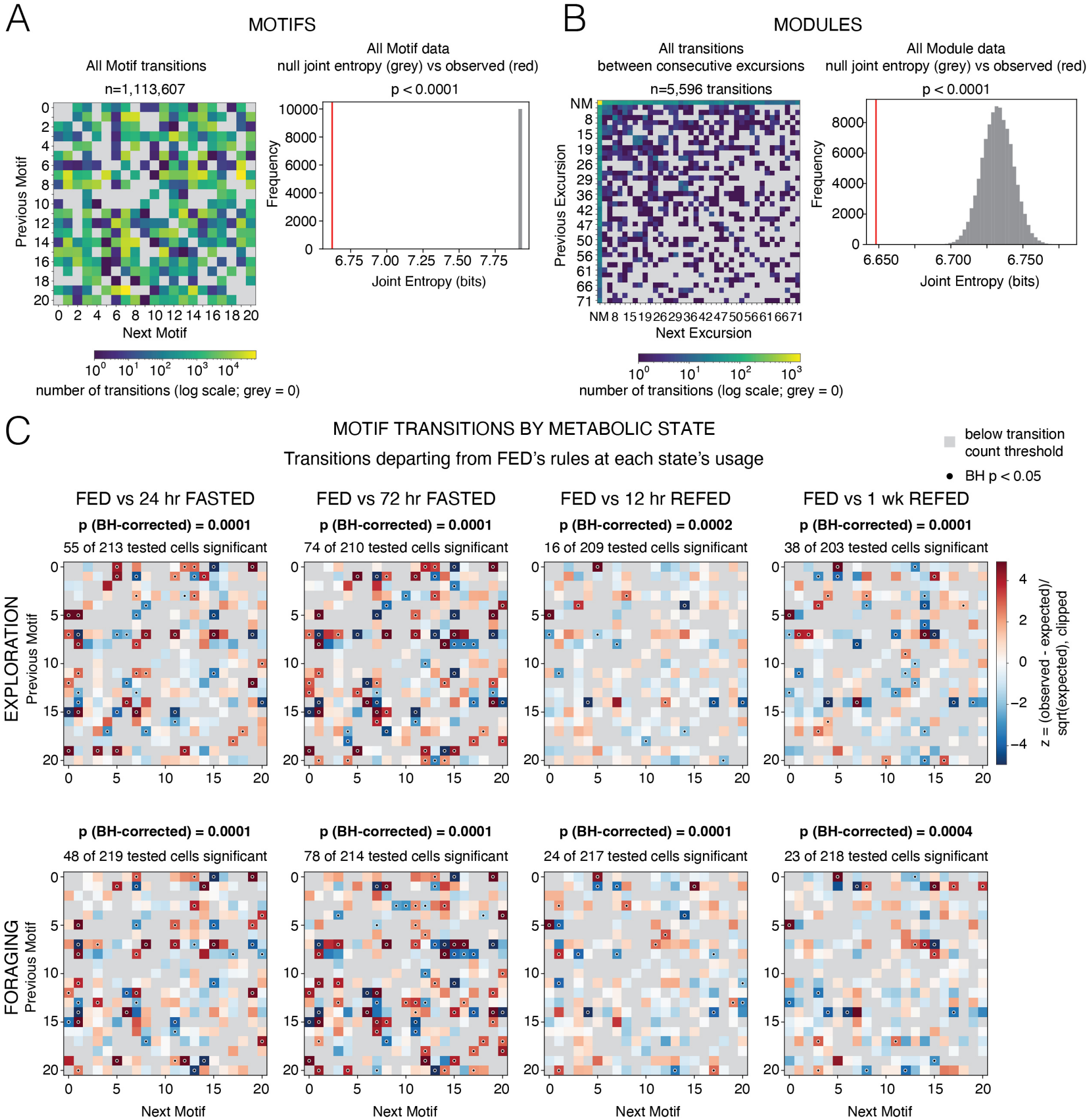
Metabolic state regulates motif and module transition rules. **A and B)** The heatmaps for motifs (A) and modules (B) show transition counts colored on a log scale. The histograms (right) compare the observed joint entropy of the transition probability matrix to the joint entropies measured from a null distribution (module runs are shuffled 100,000 times with self-transitions; motif runs are shuffled 10,000 times, destroying first-order transition structure but preserving the marginal distribution of motif expression; no self-transitions; motifs are not swapped across excursions). **C)** Each heatmap compares metabolic state transitions against the fed baseline showing state dependent changes to motif expression sequences during the Exploration (top) and Foraging (bottom) phases. Rows are the previous motif and columns the next motif in the sequence. The shared-rules model (see Methods) gives each state an expected count for every transition: the number mice would make if they followed the odds ratios common to both states according to their own motif usage. Color shows the compared state’s Pearson residual, (observed − expected) / sqrt(expected). Red: transition is more frequent in that state than in fed mice once usage is accounted for; Blue: transition is less frequent. Null distributions come from 10,000 random reassignments of state labels to mice, with the residual recomputed from the same fitted counts each time. Each transition’s p-value is the share of reassignments with an absolute residual at least as large as observed. Black dots mark BH-p < 0.05, corrected across all tested transitions of the eight comparisons. Grey cells were not tested and reflect self-transitions and transitions with an expected count below 5. The color scale is clipped at the 95th percentile of |residual|.

We next asked whether metabolic state changes the sequence order independently from how often each behavior unit is used. We tested motif transitions only, since module transitions were too sparse for this frequency-controlled analysis. For each motif, we asked which motif mice tended to perform next, using a measure (the odds ratio) that is not affected by how often each motif occurs (Methods). Every state differed from fed in both the Exploration and Foraging phases (**Fig. 6C** and **S5C**). The number of significantly changed transitions was largest after a 72-hour fast (Significant motif transitions relative to fed: Exploration: 74, Foraging: 78) and smallest for the 12-hour refed state (Exploration: 16, Foraging: 24). Significant changes to motif transition rules persisted in the one-week refed state (Exploration: 38, Foraging: 23). Together, these results show that ordering rules govern motifs during foraging, that metabolic state changes some of these rules, and that these changes last at least one week after a 72-hour fast.

### Metabolic State Changes Which Motifs Make Up Each Module

Metabolic state could change not only which foraging strategy a mouse chooses (excursion module) but also the movements it uses to carry out that strategy (**Fig. 7A**). Modeling motif composition within individual modules identified several Exploration- and Foraging-phase modules with significant state-dependent motif shifts (**Fig. 7B–C**). The same module was executed with a different motif makeup depending on internal state, producing state-specific behavioral dialects in which module identity was preserved but its motif composition changed (**Fig. 7D,E**). Together with the transition analysis, these results show that foraging is organized hierarchically: motifs make up modules, and transitions between them follow non-random rules. Metabolic state acts at every level, changing which modules mice select, the rules that order motifs, and the motifs used within each module, so hunger and refeeding shape not only which strategy a mouse uses but also how it carries it out.

**Figure 7.**
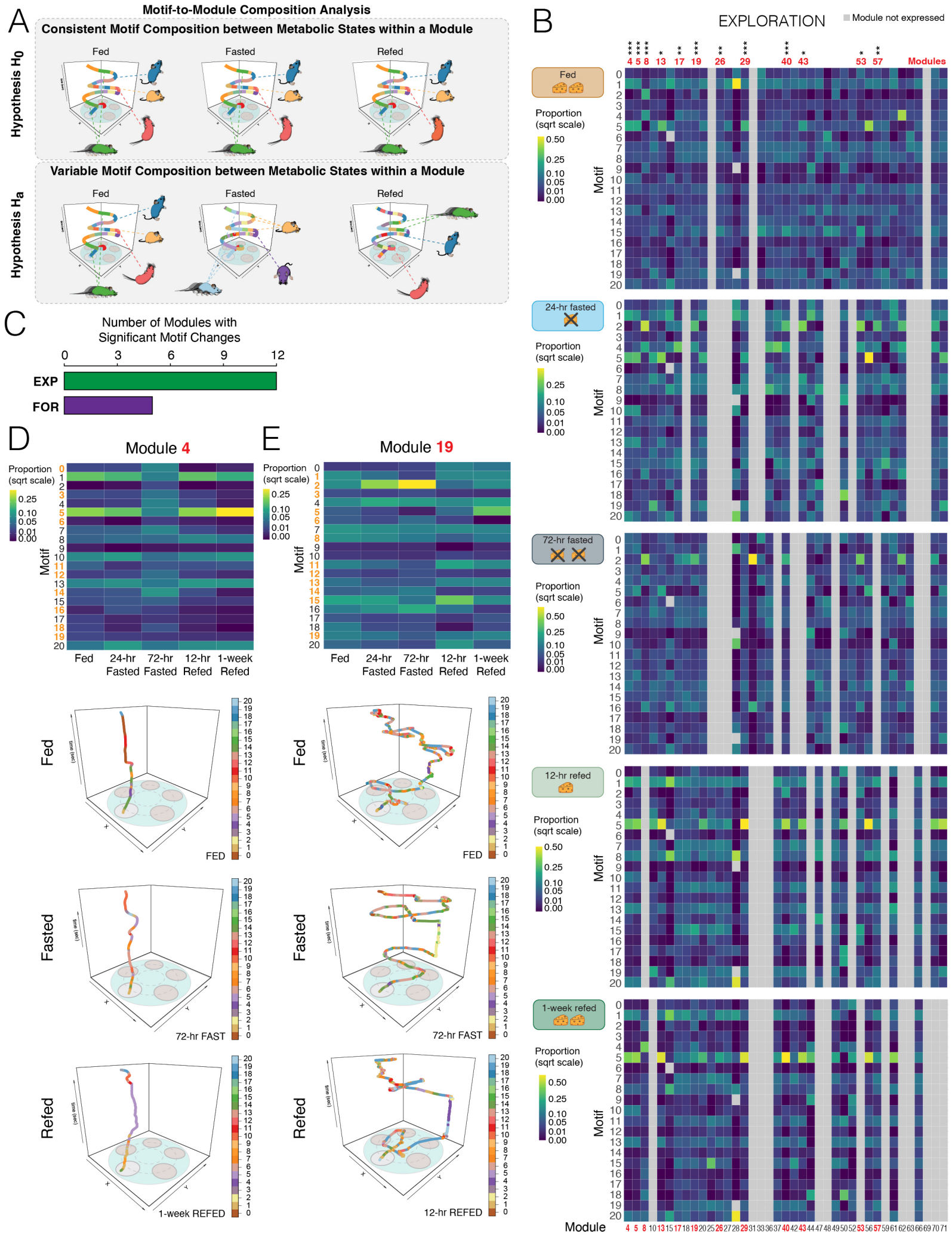
Metabolic state reconfigures motif composition within foraging modules. **A)** Schematic of the motif-to-module composition hypotheses. Two competing hypotheses are contrasted: (H_0_) within-module motif composition is invariant across states; (H_a_) within-module composition is state-dependent. Mouse renderings illustrate hypothetical executions of a single module type under Fed, Fasted, and Refed conditions for each hypothesis. **B)** Motif composition fingerprints across all 39 modules and five metabolic states during the Exploration phase (Foraging phase was also analyzed). Each block corresponds to one metabolic state (Fed, 24-hr fasted, 72-hr fasted, 12-hr refed, 1-week refed). Within each block, rows are the 21 motifs (0–20) and columns are the 39 modules indexed by their DeepFeats cluster IDs (non-sequential; inherited from the Ward.D2 clustering tree). Cell color encodes the within-module proportion of frames labeled with each motif, computed per mouse per module per state and then averaged across mice (sqrt scale). Gray cells denote modules not expressed in that state. Asterisks above the module-column headers denote BH-FDR < 0.05 (*), < 0.01 (**), and < 0.001 (***) from the per-module negative-binomial GLMM likelihood-ratio test with twelve Exploration-phase modules passing BH-FDR < 0.05. **C)** Bar chart shows the number of modules with significant state-dependent shifts in motif composition, by assay phase. EXP (Exploration) = 12 significant modules (4, 5, 8, 13, 17, 19, 26, 29, 40, 43, 53, 57); FOR (Foraging) = 5 significant modules (25, 31, 33, 37, 69). Modules identified by the per-module negative-binomial GLMM likelihood-ratio test with global BH-FDR correction (FDR<0.05). **D, E)** Examples of module shifts in motif composition by state. Exploration-phase Module 4 (D) and 19 (E) show significant shifts in motif composition across states (motifs with significant expression changes are colored orange (BH-p < 0.05)). Top: Heatmaps show per-motif proportion within Module 4 and 19 excursions; y-axis: motifs 0–20, x-axis: metabolic states. Color scale as in (B). Bottom: Examples of Module 4 (D) and 19 (E) excursions for fed, 72-hr fasted and 12-hr refed states with different motifs highlighted by color (motifs 0-20). The data show how within-module motif composition shifts by state.

### Module and Motif Expression Predicts Foraging Outcomes and Motif Expression Positions Individual Mice Along a Fasting-to-Recovery Axis

If metabolic state predictably organizes how mice forage, foraging behavior patterns should reveal internal metabolic and physiological states. We tested this by training models to predict states from motif and module expression frequency. For the five metabolic states, a logistic regression classifier trained on the expression frequencies of motifs and modules across Exploration and Foraging phases achieved a macro F1 of 0.74 and 0.59 for motifs and modules, respectively (**Fig. 8A, B and D**). For classifications of the three primary metabolic states, Fed, Fasted (24-hr + 72-hr), and Refed (12-hr + 1-week), we observed high F1 scores of 0.95 for motifs and 0.9 for modules (**Fig. 8C and E**). These results show that motif and module use predicts metabolic state, including differentiating the refed state from fed and fasted states. Motifs gave more accurate predictions than modules, which suggests that metabolic state shows up most clearly in how mice move, not just in which strategies they choose.

**Figure 8.**
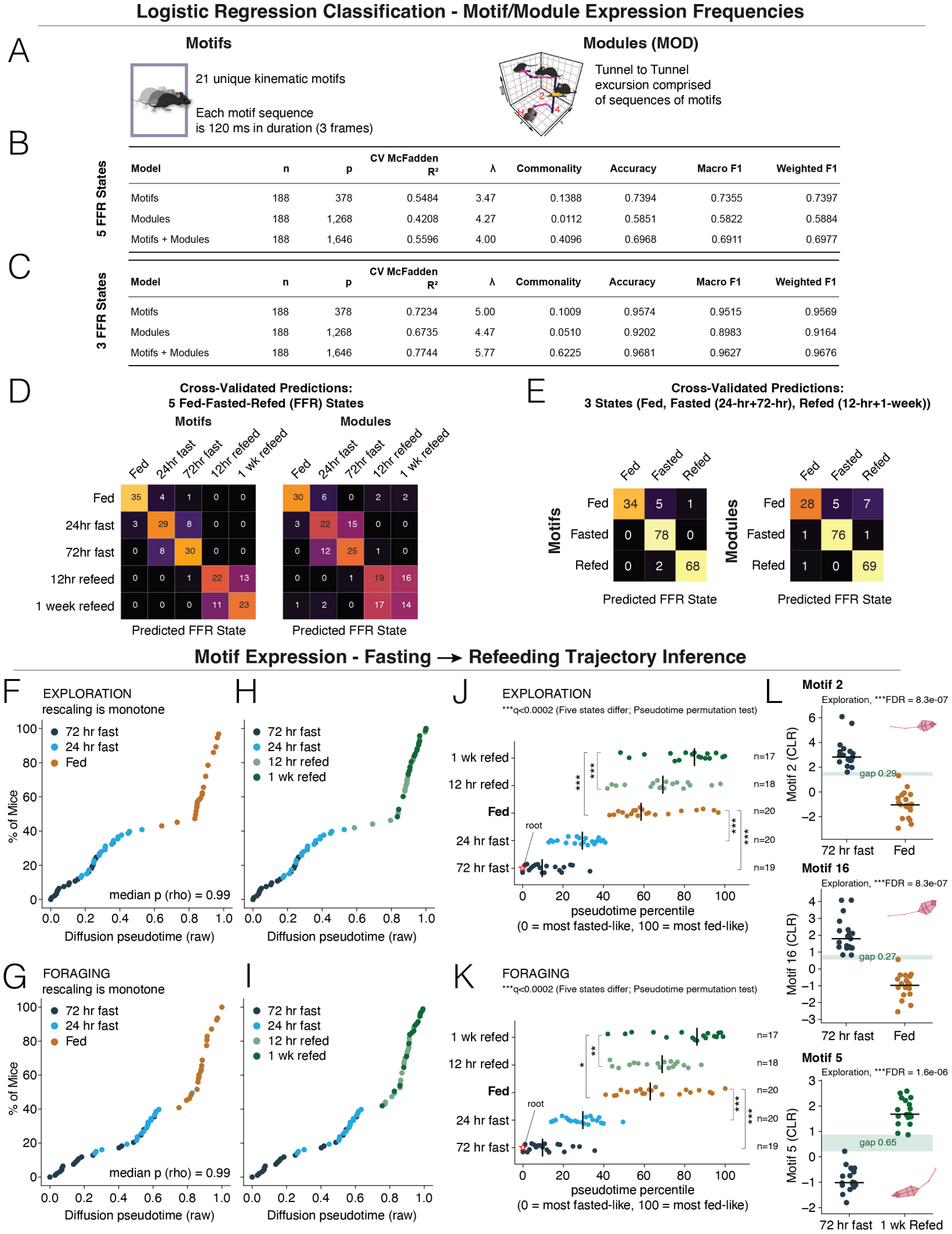
Motif and module expression predict internal state and motif expression profiles place individual mice along a fasted-to-fed behavioral axis. **A-E)** Logistic regression classifiers trained on motif, module, or motif + module expression aggregated from the Exploration and Foraging phases data yielded accurate classifications of mouse metabolic states for 5 state (B,D) and 3 state (C,E) classifications (5-fold cross validation). **F-K)** The dot plots show pseudotime analysis results for individual mice based on their motif expression profiles for Exploration (F,H) and Foraging (G,I) phases, revealing the progression of individual mice along a fed-to-fasted trajectory (F, G) and a fasted-to-refed trajectory (H, I) (pseudotime trajectories are anchored by fed state; x-axis is the raw diffusion pseudotime scores). (J, K) One-week refed mice significantly overshoot the fed baseline trajectory in both phases (one-sided pseudotime permutation test on the difference in group medians; 10,000 label shuffles). Motif profiles position individual mice (x-axis is the ranked pseudotime score from most fasted to most fed like motif profiles; y-axis is metabolic state). BH adjusted p-values shown: ***FDR<0.001, ** FDR<0.01, * FDR<0.05. **L)** Plots show the centered log-ratio (CLR) for gatekeeper motifs that differentiate mice by state. Motifs 2 and 16 differentiate all 72-hr fasted from all fed mice, and Motif 5 differentiates 72-hr fasted mice from 1-week refed mice. Two-sided Mann–Whitney U test. BH adjusted p-values shown (FDR).

To test whether behavior tracks how far each mouse has progressed from fasting to recovery, we used each mouse’s motif composition (the fraction of time spent in each of the 21 motifs) in each phase. Using diffusion pseudotime, a method that orders samples along a continuous path, we built a single axis from these profiles that runs from the most fasted-like (score 0) to the most fed-like (score 100) mouse (**Fig. 8F,G**; Methods). The axis was defined by separating fed from 72-hr fasted mice and then tested on groups whose labels played no part in defining it. 24-hr fasted mice fell between the two (Exploration median 29.6, versus 9.7 for 72-hr fasted and 58.6 for fed; **Fig. 8F**), with the same order in the Foraging phase (**Fig. 8G**), so the axis tracks fasting duration, not simply the two groups used to build it. After 12 hrs of refeeding, mice did not differ significantly from fed mice (**Fig. 8H–K**). One-week refed mice, however, moved significantly past fed mice on the fed-like end of the axis (**Fig. 8J,K**), in both phases and whether the axis was rooted at the 72-hr fasted or the fed extreme. Rebuilding the axis from each of the other 18 72-hr fasted mice gave rankings that agreed closely with the original root (Exploration phase: median Spearman ρ = 0.99; Foraging phase: median ρ = 0.99). A single foraging session therefore places each mouse along the course of fasting and recovery, so motif composition can serve as a non-invasive readout of individual nutritional state.

We identified key “gatekeeper motifs” that differentiate states in the pseudotime trajectory. For example, in Exploration, two motifs separated every fed mouse from every 72-hr fasted mouse (**Fig. 8L**; motif-2 and −16). By one week of refeeding, four motifs separated every 72-hr-fasted mouse from every 1-week refed mouse (motif-2, −5, −11, and −16; **Fig. 8L (see motif-5)**). These results show that a single behavioral session places each mouse on a continuum that runs from fasted, through fed, to a post-refeeding state beyond fed, which means animals can be compared by their motif profile on this axis rather than only by the treatment they received.

Finally, we asked whether motif and module expression predicts what a foraging mouse achieves, including distance traveled (a proxy for effort) and food consumed (reward). Motif expression predicted both outcomes, with 16 to 19 of the 21 motifs significantly linked to distance, food consumed or both across the two phases (**Fig. S6A– C**). Modules were more selective: 11 to 16 of the 39 modules significantly predicted each outcome, some with more food and some with less (**Fig. S6D**). In the Foraging phase, modules predicting greater intake, such as mod-25 and mod-33, were fasting-activated modules identified above, and those predicting less intake, such as mod-17, mod-18 and mod-26, were refeeding-activated. States that increased intake therefore also increased use of the modules linked to higher intake, so our motif-to-module schema predicts foraging outcomes rather than merely describing behavior.

### Transformers pre-trained on motif sequences learn sequential structure that predicts metabolic state from random foraging windows

Most methods for inferring an animal’s internal state from behavior rely on overall outcomes, such as total food eaten ^14^. Those measures need extended observation periods and cannot track state as it changes. We asked whether motif expression patterns can reveal an animal’s internal state from any short window of spontaneous behavior. If they can, behavior itself becomes a moment-to-moment readout of internal state. To test whether foraging motifs make this possible, we asked whether a model trained on foraging sequences learns rules that exceed a first-order Markov model, generalize to unseen behavior sequences, and carry metabolic-state information unreachable by frequency-only models. We collapsed each frame-level motif stream into segments of runs of consecutive identical motifs, each encoded as motif identity, arena zone, and duration **(Fig. 9A,B)**, and pre-trained a segment-level causal transformer on these sequences by self-supervised next-token prediction (**Fig. 9C**). Mice were split at the animal level, so no test-mouse sequence contributed to pre-training or classifier training.

**Figure 9.**
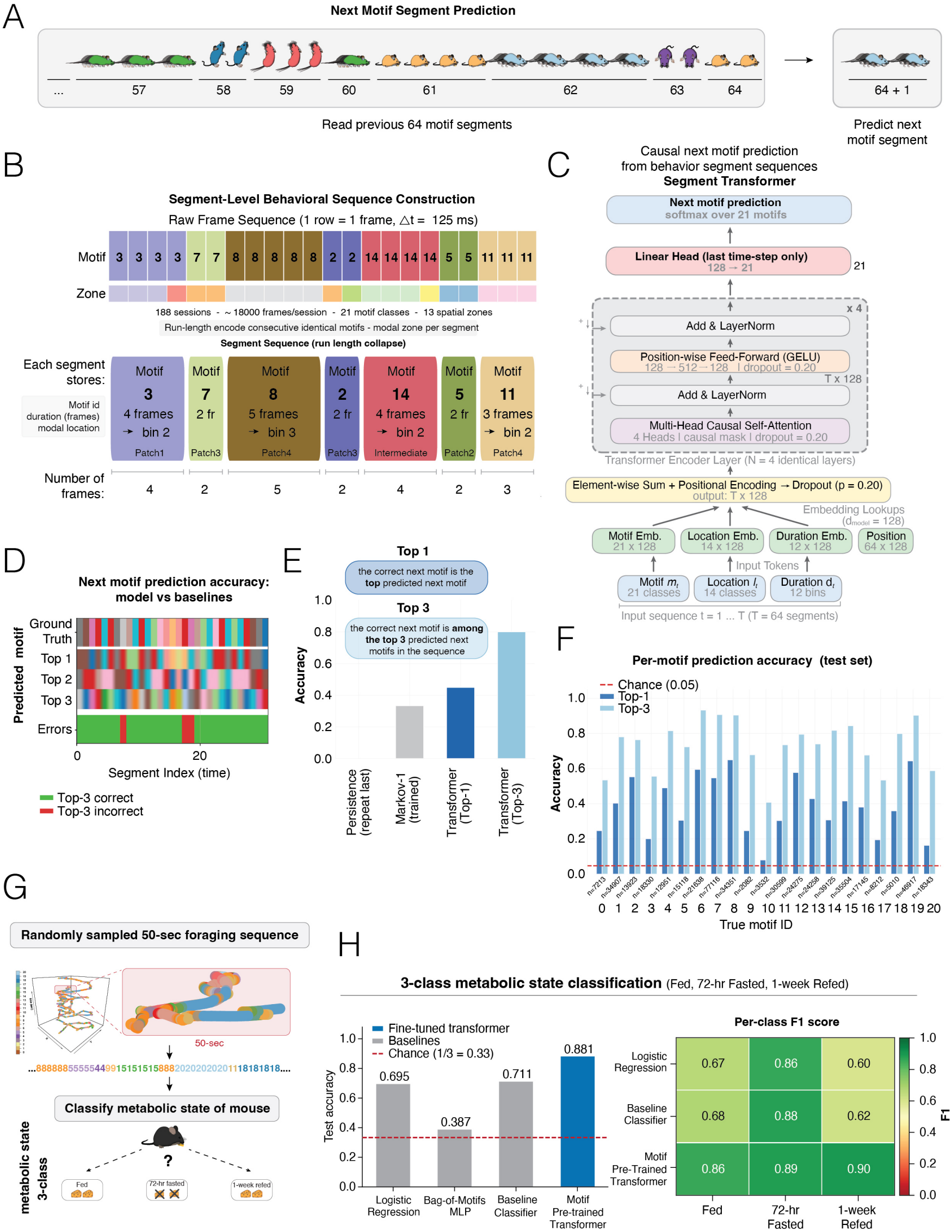
Higher-order motif sequence dependencies enable predictions of internal states from random windows of free naturalistic behavior. **A)** A schematic overview of the self-supervised pre-training objective. The model observes a running context of 64 consecutive motif behavioral segments (positions 57–64 shown) and predicts the identity of the next (65th) segment. Segments, not individual frames, are the prediction unit. **B)** The segment-level behavioral data tokenization strategy. Frame-level streams of motifs, each carrying paired motif and arena-zone labels, are collapsed by run-length encoding such that contiguous runs of the same motif merge into one segment. Each segment is a triplet encoding motif identity (21 classes), modal arena zone, and duration. This compresses a typical 45,000-frame session into hundreds of segments while retaining motif identity, location, and dwell time. **C)** The Segment-Transformer architecture. Triplet tokens feed three parallel embedding tables (motif, location, duration; d_model = 128) summed with a learned positional encoding and passed through N = 4 causal TransformerEncoder layers (4-head self-attention; GELU feed-forward, 128 → 512 → 128). A linear head (128 → 21) with softmax produces the predicted distribution over the 21 motif classes. Training hyperparameters, data splits, and the duration-weighted loss are in Methods. **D)** The plot shows the next motif prediction accuracy measurement framework. Teacher-forced prediction for a representative held-out session is shown (Trial 7, Arena 2, Foraging phase, 24-hr fast; top-1 = 0.484, top-3 = 0.903). Strips are colored by motif identity (21-color palette); rows: Ground Truth motif sequence, Top-1/2/3 ranked next motif predictions, and an Errors row (green = correct next motif identity within Top-3 ranked next motifs, red = next motif not among Top-3). **E)** Bar plot showing next-motif prediction accuracy on the held-out test set. Persistence-based prediction (“repeat the last motif”) is 0.000 by construction, since run-length encoding forces consecutive segments to differ. Markov-1 reaches 0.334, the ceiling from a single step of context. The pre-trained SegmentTransformer achieves top-1 = 0.449 and top-3 = 0.800; the 11.5-percentage-point top-1 gap over Markov-1 shows the improvement involves motif sequence pattern learning beyond the first-order rule. **F)** Bar plot of per-motif top-1 (dark blue) and top-3 (light blue) model prediction accuracy for each motif class (motif IDs 0–20). Per-class counts span n ≈ 2,000–77,000. Red dashed line at 0.05 marks chance under a uniform 21-class prior. **G)** The schematic depicts the transfer learning task of the pre-trained model for fine-tuning and the classification of internal metabolic states from random windows of foraging behavior. A 50-s foraging window (8 Hz; 400 frames) from a held-out mouse is shown as a 3-D keypoint trajectory colored by motif identity, with the run-length-encoded segment sequence (motif, modal location, duration) below. The fine-tuned pre-trained SegmentTransformer reads the window and emits a 3-class metabolic-state prediction (Fed, 72-hr fasted, 1-week refed). Test-mouse sequences never contributed to model fine-tuning (mouse-stratified split). **H)** Plots showing the 50-s foraging window three-class classification results on the held-out test mice. Left: Bar plot showing test accuracy for four classifiers against a chance line at 1/3 — logistic regression (0.695), bag-of-motifs MLP (0.387), baseline MLP classifier (0.711; all frequency-only, gray), and the motif pre-trained transformer fine-tuned end-to-end (0.881, blue), which exceeds the best frequency-only baseline by 17.0 percentage points. Right: per-class F1 heatmap (3 classifiers × 3 states); the pre-trained transformer reaches F1 = 0.86/0.89/0.90 for Fed/72-hr fasted/1-week refed. Accuracies are held-out test accuracies under a mouse-level split (94 unique animals; train/val/test = 51/9/19 mice, no unique-ID overlap). Foraging window: 50 s at 8 Hz (400 frames); 3-class chance = 0.333. Full hyperparameters and the fine-tuning protocol are in Methods.

Pre-training captured behavior context structure beyond the first-order ceiling. A first-order Markov model, the mathematical ceiling attainable from one step of context, predicted the next behavior segment at 33.4% accuracy; the transformer reached 44.9% accuracy, thereby exceeding the Markov-1 ceiling by 11.5 percentage points (**Fig. 9D-F**). The transformer achieved 80.0% accuracy in predictions of whether the correct next motif in the sequence was among the top 3 predicted next motifs (top-3). Thus, the transformer captures higher-order dependencies conditioned on behavioral history beyond the immediately preceding state.

The pre-trained transformer was then fine-tuned to classify metabolic state from random 50-second held-out foraging windows and compared against frequency-only baselines (**Fig. 9G**). We focused the primary analysis on a 3-class discrimination of Fed vs 72-hr fasted vs 1-week refed. On this 3-class task the transformer reached 88.1% accuracy, a 17-percentage-point advantage over the best frequency-only model (**Fig. 9H**). On the harder 5-class metabolic state classification task with a chance of 20% it reached 57.9% accuracy, 11.5 percentage points above the baseline MLP of 46.4%. The results show that motif sequence carries metabolic-state information that motif-frequency lacks, and models of motif expression sequences can reveal an animal’s internal state from a random short window of spontaneous foraging behavior.

## DISCUSSION

For foraging, it has been unclear how to divide behavior into units that map onto internal states and mechanisms. Internal state is usually measured by how much an animal eats, moves or works for reward. Here, we show that it also changes how spontaneous behavior is organized, so behavioral structure is itself a readout of internal state. We measured this organization at two levels that separate what a mouse decides to do from how it does it: round-trip excursions from a home base, which capture strategy, and sub-second motifs, which match the timescale of motor and action-selection circuits. Across 94 hours of foraging in five metabolic states, metabolic state acted on both levels of our 39 modules and 21 motifs. It changed which modules mice used (13 appeared only in specific states), how often motifs occurred in each zone, which motifs made up each module, and the order of motifs independent of their frequency. A single 72-hour fast left a behavioral signature that lasted at least one week after body weight recovered, and state could be identified in individual mice from random 50-second windows. Spontaneous foraging therefore carries a trace of an animal’s metabolic history, and its discrete, state-regulated units give genetic and circuit studies defined targets within natural decision-making.

Our ethology toolkit addresses three problems common to studies of naturalistic behavior in complex environments ^26,27,33,51,67–69^: tracking errors, arbitrary unit definitions, and interpretation, including the difficulty of separating changes in how often movements occur from changes in their order. Tracking errors can be technical or due to occlusion of the body by features of the environment. Existing correction methods, such as DISK ^51^, fill in keypoints already flagged as missing and align each sequence to one estimated heading, which fails when the keypoints used for alignment are themselves wrong. TRACE-net instead corrects pose estimates in coordinate space and is equivariant to the animal’s position, orientation and size, so it learns body geometry once and applies it anywhere in the arena with no alignment step. It finds and fixes wrong keypoints (jitter, displaced points, left-right reflections and identity swaps) as well as missing ones, including those tracking hidden body parts, without being told which are in error. It trains on labels generated by an aggressive cleaning rule, so it needs no human labels beyond those used for the vision model. TRACE-net reduced missing keypoints about tenfold and high-frequency jitter power, giving tracks clean enough to analyze behavior at sub-second timescales from vision models trained on as few as 200 labeled frames.

The second and third problems concern how naturalistic behavior is divided and modeled. We set unit boundaries on biological grounds, then kept only units that passed stability tests. Modules are bounded by departures from and returns to the home base, the natural unit of central-place foraging, and DeepFeats can segment excursions around any salient landmark, such as a nest, burrow or feeding site. Motifs are sized to the hundreds-of-milliseconds timescale of sensorimotor and action-selection computations ^58–62^. Within these bounds, modules had to pass a reproducibility test across data partitions, and motifs came from the most stable clustering solution, built on features unaffected by position, orientation, size and reflection. Grounding boundaries in ethology and neural timescales, then letting stability and reproducibility decide the categories ^71,72^, limits arbitrary modeling choices, a central concern in behavioral decomposition ^31,33^. For modeling, we fit transition odds ratios per mouse (how strongly one motif favors a given next motif relative to another), which separated changes in motif order from changes in motif use, something pooled transition matrices cannot do. We tested state effects against null models that preserve motif use ^30,70^. Logistic regression, pseudotime ranking and our motif-trained transformer then turned these behavior units into measures of internal state in individual animals. Because every step works on coordinates or discrete behavior units segmented by environmental features or movement, rather than raw video, several components of the methodology can transfer to other behaviors, naturalistic environments, and manipulations.

Foraging is usually studied through a few decision variables. Optimal foraging theory predicts when an animal should leave a patch from its rate of energy gain and the cost of travel ^73,74^, and neuroscience studies test these decisions in simplified patch-leaving tasks scored by residence time, intake or choice, often with reinforcement-learning models ^9–11,56,75–77^. These approaches measure how long and how much, but not the behavior between measured actions. Conversely, work decomposing behavior into stereotyped elements ^27–30,78^ has mostly used open arenas without spatial structure or resource tradeoffs, so those units describe how animals move rather than how they forage. Our approach combines the two. It identifies excursion strategies (modules ^53^), and the sub-second movements (motifs) and rules that compose them, in an arena with distinct affordances (the actions an environment makes possible ^12,13^), resource tradeoffs and a learned food location that changes between phases. Patch decisions play out within modules, motifs show how each strategy is carried out, and some significant state effects on motifs appeared only at specific locations, such as digging at a patch or retreating to the home through a tunnel. Behavioral units can therefore be better tied to the foraging problems animals actually face in the wild.

Our data also show how foraging is assembled: motifs make up modules, and both levels follow ordering rules. Module transitions were non-random in four of ten phase and state combinations, so the strategy a mouse chooses next can depend on the one it just used, including whether it repeats it. Central-place foraging therefore shows signs of a structured sequence of home-anchored strategy choices rather than fully independent decisions. Motif transitions were non-random in every combination, and a transformer predicted the next motif segment beyond the limit of a first-order model, so each movement depends on more than the one before it. Metabolic state reshaped this assembly without changing the set of parts: every motif appeared in every state, but several modules were built from different motif mixes depending on state, so the same foraging module strategy was performed in a state-specific dialect. This organization fits a long line of work in which behavior is built from units ordered by rules that internal state can change, from Tinbergen’s hierarchy of instinct ^35,37^ and birdsong syntax ^39,79^ to the nested control of action sequences in worm and mammalian circuits ^40,41,80–83^. Finding these rules in foraging, a behavior shaped by an open and variable environment, gives mechanistic studies targets at several levels, such as how the brain sequences strategies and builds each one from shared movements, and opens natural decision-making to the circuit and genetic methods developed for simpler, more constrained tasks.

We found that the same measures that track an animal’s current internal state also carry traces of its past. Like the metabolic, hypothalamic and feeding changes that can outlast body weight recovery ^19–21,84^, foraging organization did not return to baseline when body weight did. One week after a 72-hour fast, regulated modules and motifs fell into three classes: persistent-trace units that kept their fasting-induced changes, refeeding-specific units that changed only in refed mice, and recovered units that returned to fed levels. Motif order still differed from that of fed mice, and refed mice moved past fed controls on the fasted-to-fed axis. Motifs 2 and 16, which separated every fed mouse from every 72-hour fasted mouse, fell below fed levels after refeeding, while motifs 5 and 11 rose. Recovery is therefore a distinct foraging state, seen in both excursion strategy and motif composition, not a return to baseline. This matches the physiology of refeeding, which differs from both fed and fasted states in hepatic lipid synthesis ^85^ and in leptin and other appetite-regulating hormones ^86–88^. It also matches the timescale of fasting-induced changes in hypothalamic feeding circuits, including structural plasticity and DNA methylation in agouti-related peptide (AgRP) neurons ^89,90^ and the gene-regulatory responses to fasting and refeeding we described previously ^22,23^. Foraging behavior thus reveals lasting effects of a fast and the physiology of recovery that body weight misses, and the units identified here offer a way to link each to its brain mechanisms.

Metabolic state affected the module and motif levels differently, which suggests effects on partly separate circuits. At the module level, about 15 of 39 modules appeared only in specific states. This fits strategy selection by energy-sensing circuits, such as hypothalamic AgRP and POMC neurons, acting through lateral hypothalamic projections to dopamine systems ^15–17,91,92^ and on prefrontal regions that weigh foraging decisions ^11,56,57,93,94^. AgRP neuron activity alone can drive foraging-related behaviors beyond feeding ^95^, making these neurons candidates for recruiting state-specific modules and module expression effects. Module choice also mattered for energy gain: in the Foraging phase, fasting-activated modules predicted greater food intake and refeeding-activated modules predicted less. At the motif level, every motif appeared in every state. Metabolic state changed only how often motifs occurred, their order, and which motifs made up a module. This pattern fits striatal and motor cortical circuits that encode sub-second actions and the transitions between them ^62,82,96,97^. Indeed, hunger can modulate exploration actions through striatal circuits ^98^. Motifs also predicted state better than modules, so internal state shows most clearly in how mice move while foraging. These circuit assignments are hypotheses for future work: manipulating energy-sensing circuits should change which modules mice use, while manipulating striatal circuits should change how motifs are ordered within them.

Standard behavioral assays often reduce behavior to summary statistics from short tests in simplified environments. This can mix distinct biological processes and has contributed to poor translation from rodents to the clinic ^99,100^, driving a shift toward measuring spontaneous, ethological behaviors in naturalistic settings ^4,101,102^. Our framework scores this behavior in individual animals, so each mouse can be placed on a relative axis by how it actually behaves, not only by the fast or refeeding it received. Because state can be classified from 50-second windows, the same approach could track internal state continuously, across a day or through recovery from an intervention. Our earlier work linked specific genes and *cis-*regulatory elements to foraging modules ^23,49,50,103^; the motif level now adds sub-second targets and the rules that order them. Naturalistic foraging can therefore serve as a quantitative phenotype that links genes, circuits and physiological state to natural decisions.

Our study has limitations. The data come from one affordance landscape (environmental context) in one species. Motifs are defined by body geometry and the general method should transfer to other settings. Modules depend on what the environment allows an animal to do, so other environments should yield different module sets, and mechanistic studies will be needed to tell which modules in different settings share a mechanism. The motif and module units are reproducible and differentially regulated by metabolic state, so the brain must distinguish them, but whether each unit’s boundaries match a distinct mechanism remains to be tested. Each state was tested in a separate cohort, so recovery was inferred across groups rather than tracked within mice. We chose this design on purpose to minimize stress. The Exploration phase requires an arena the mouse has never seen, which repeated testing would remove. Our own results also show that a single fast changes foraging for at least a week, so testing one mouse across fasted and refed states would carry each state’s effects into the next. The pseudotime axis places each mouse individually, and the 24-hour fasted group fell between the 72-hour fasted and fed groups even though its labels played no part in building the axis, which supports a shared trajectory. Longitudinal recordings in a design suited to repeated testing would confirm that individual mice follow this trajectory. States were defined by fasting and refeeding duration, not measured hormones, and a 72-hour fast is severe ^104^, so mechanistic studies are needed to dissect the effects of stress from energy deficits, although graded effects from 24 to 72 hours point to a role for energy deficit. Refeeding was sampled only 12 hours and one week after a 72-hour fast, so whether persistent effects last longer, or depend on fast length, remains open. With about 9 mice per sex per state, sex was a covariate, but sex-specific effects could not be tested. Each limitation can be addressed with the same tools, making our methods and naturalistic foraging a practical system for studying how mechanisms shape natural decisions.

## METHODS

### Animals, metabolic states, and foraging assay

#### Housing and Husbandry

All experiments were conducted in compliance with protocols approved by the University of Utah institutional animal care and use committee (IACUC). Male and female C57Bl/6J mice (Jackson Labs (000664)) were bred and housed on ventilated racks at the University of Utah Comparative Medicine Center on a 12hr reverse light cycle, 22:00 on and 10:00 off, with an ambient temperature range of 20-25C. All mice were given water and food (Harlan-Teklad 2920X soy protein-free) ad libitum before the start of food restriction and behavior assays.

Male and female 8-12wk old C57BL/6J mice (males **23.0–32.5 g** (mean 25.8 ± 2.0), females **16.6–22.9 g** (mean 19.1 ± 1.5)) were tested in independent cohorts across five metabolic states: Fed, 24-hour fasted, 72-hour fasted, 12-hour refed, and 1-week refed. Fasted states were produced by withholding food for 24 or 72 hours with water available. Refed states were produced by returning unrestricted food for 12 hours or 1 week after a 72-hour fast; body weight was restored to the fed baseline within the 1 week. The study comprised 94 mice and yielded 94 hours of foraging video: Fed = 20, 24-h fasted = 20, 72-h fasted = 19, 12-h refed = 18, 1-week refed = 17.

Before testing, mice were habituated to sand (Jurassic play sand, Jurassic Sand) and seeds (whole millet, Living Whole Foods) in their home cage for two days. On day 1, seeds were scattered on a layer of sand in a Petri dish placed on the bedding. On day 2, the seeds were buried under the sand so that mice had to dig to retrieve them. Mice were tested under five metabolic conditions: fed, 24-h fasted, 72-h fasted, 12-h refed, and 1-week refed. In every condition, mice were single housed in the testing cage for 24 h before testing to acclimate to it, and behavioral testing began at 10:00. The timing of this move relative to food deprivation and refeeding differed between conditions. Fed mice were moved to the testing cage on day 2 of seed habituation, and food was available throughout the test. For the 24-h fasted condition, food was removed when mice were moved to the testing cage, so the fast coincided with the acclimation period. Mice in the 72-h fasted, 12-h refed, and 1-week refed conditions were moved in their original groups to a clean cage without food after habituation (to ensure complete fasting), beginning at 10:00 and 22:00 for the 12-h refed mice. The 72-h fasted mice were single housed in the testing cage, still without food, at 10:00 on the third day of the fast (hour 48) and tested at hour 72. The 12-h refed mice were moved to the testing cage at 10:00 on the third fasting day, 12 h before food was returned at 22:00 (hour 72), and were tested 12 h after refeeding. The 1-week refed mice had food returned to the group cage after the 72-h fast and were moved to the testing cage, with food, 24 h before testing one week later. Body weight was measured on the test day and, where available, before food deprivation and at refeeding. Water was available ad libitum at all times.

The testing cage is an altered mouse cage (Thoren, #9) that has been equipped with an opaque 3D printed tunnel and lockable door. The custom designed tunnel (Meiccoms Engineering & Prototyping LLC, Spanish Fork, UT, USA) is 6cm in diameter, 18cm long, with stairs leading upward to an opening to the arena. The mice have access to explore the tunnel when the door is closed. Testing is performed during the dark cycle when mice are most active. For testing, mice are moved into the behavior room prior to the start of testing for at least 30min of habituation to the new room. All testing is performed in the dark and video recording is done using infrared illumination and all manual procedures are done in the dark using red light.

Behavior was measured with a spontaneous central-place foraging assay described previously ^23,50,53,103^, an arena with four sand patches (Patch 1 to Patch 4) connected to a home cage by a tunnel (**Fig. 1B**). At the start of testing, the testing-cage is attached to the arena via the tunnel and the door is opened, allowing the mouse access to the arena, and video recording starts for the Exploration phase. Mouse behavior is recorded continuously during the 30 min Exploration phase trial under infrared lights. After completing the Exploration phase, the mouse is returned to the testing cage until the Foraging phase 4 hours later. For the Foraging phase, the testing cage is again attached to the tunnel allowing access to the arena for the Foraging trial. Video recording of the Foraging phase is performed for 30 minutes. After testing, mice are placed in their home cage with food and are returned to the mouse colony room. Between each Exploration and Foraging phase trial, the entire arena, including walls, platform, and tunnel is wiped clean with 70% ethanol.

#### Preparation of sand and seed patches for the foraging assay

Three white melamine patches (Carlisle S275, diameter 5.5cm, depth 4cm) were filled with 65g of sand. For the Exploration phase, one additional patch is filled with 50g of sand covered with 2.5g of seeds. On top of the seeds, a layer of 12g of sand is added to cover seeds. This sand is then covered with 0.5g of seeds. This patch is placed in position 2 in the arena. For the Foraging phase, one patch is filled with 50 g of sand, 3g of seeds on top of sand and additional 12g of sand to cover all seeds. This patch is placed in position 4 in the arena. All patches are weighed before and after the trial to measure the sand displaced from each patch. Remaining seeds and hulls left in the patch and on the platform are weighed after each Exploration or Foraging trial to determine the amount of seeds consumed by the mouse during the trial. Used sand is collected after every trial and set aside. At the completion of all testing, the used sand is autoclaved before reuse in future trials.

#### Foraging arena construction

The assay cylinder walls were custom built with acrylic plastic (Delvies Plastics, Salt Lake City, UT, USA). The cylinder is made from a transparent acrylic tube and the 0.4 cm thick walls raise 50 cm above the platform, and were roughened with sandpaper to limit glaring and recording artifacts. The foraging platform sits on a supportive base and both are made from 0.5cm thick machine cut white matte ABS (Meiccoms Engineering & Prototyping LLC, Spanish Fork, UT, USA) with five 5.5cm diameter holes, one of which the 18cm long tunnel enters from underneath. The platform has a diameter of 35cm and sits 9.5 cm above the testing cage floor. The distance between the center of each 5.5cm hole patch is 16cm, and 12cm from center of platform.

### Video Acquisition

Foraging video was recorded with a Basler GenICam camera, 800×600 resolution, 25 fps, IR illumination.

### Foraging Excursion Module Detection (DeepFeats segmentation and classification)

Our DeepFeats approach for analyzing modularity in foraging was performed as previously described ^23,50,53^, with modifications and advances. In this study, excursions were built from TRACE-net-corrected keypoint tracks, using the body-center keypoint as the animal’s location. Regions of interest (patches 1–4, tunnel, wall and center zones) were defined as fixed regions in arena coordinates. To ensure the tracking is equivalent across different mice, a Procrustes transformation of the XY coordinates was performed to put every tracking file in the same coordinate space. The track coordinates were zeroed to the center of the tunnel to the home cage. We then generated custom code to parse the raw tracking files into discrete, round trip home base excursions from the home cage tunnel. Each excursion is assigned a unique ID key that we call the Concise Idiosyncratic Module Alignment Report (CIMAR) string key. It stores the coordinates of the excursion in the data and the CIMAR string includes metadata regarding the mouse number, excursion number, sex, age, genotype, and phase. Next, custom code compares the CIMAR coordinates to the raw tracking data files and constructs a new dataset that extracts 52 measures from the tracking output, and summarizes each excursion into a 52-dimensional behavioral feature vector (phenovector) describing its spatial and temporal structure. The 52 measures are designed to capture a relatively comprehensive array of different behavioral and locomotor parameters, as well as describe interactions with food and non-food containing patches and exposed regions in the environment. These measures consist of shape, frequency, order and location statistics of an animal’s X and Y movements, numbers of visits and time spent at different features in the arena, including food patches (Patches#2 and 4), non-food containing patches (Patches #1 and 3), the tunnel zone, wall zone and center zone of the arena and data describing locomotor patterns, including velocity, gait and distance traveled. The 52 measures for each excursion are scaled (normalized and centered across excursions) because they are in different units. Phenovectors were reduced to 22 principal components (94.9% of variance) and classified by unsupervised hierarchical clustering using the “hclust” function in R (Ward.D2 linkage; dynamic tree cutting with deepSplit = 4 and a minimum cluster size of 10). In our study, Dynamic Tree Cut will deeply cut branches in a dendrogram generating large numbers of small clusters if there are few bona fide relationships in the data. Thus, to test whether bona fide clusters of excursions exist in the data we implemented a random sampling procedure in R in which we randomly sample from the matrix of the retained behavioral measure data to break the relationships between the excursions and the measures. The sampled null data matrix is then subjected to the same clustering and quantification procedure to determine the number of clusters found by Dynamic Tree Cut ^105^. A null distribution is created from 10,000 iterations and compared to the observed number of clusters, which is expected to be significantly less than the null due to bona fide biological relationships between the excursions and set of retained measures. A lower tailed p value was computed to test this outcome.

Cluster reproducibility was assessed by our published permutation testing framework ^23^, and clusters reaching significance (FDR < 0.1) were retained as modules. From 5,784 excursions across the 94 mice and both phases, hierarchical clustering produced 71 candidate clusters, of which 39 were significant and defined the module vocabulary (Fig. 3A, Fig. S2). Modules are denoted mod-#; excursions not assigned to any module are labeled non-modular (nM).

### Metabolic-state regulation of time at arena locations

To test how metabolic state regulates the time mice spend at different locations in the arena and home cage, we modeled time at location with a gaussian generalized linear model (glm, family=”gaussian”). The full model includes the main effects and interactions (logCumTime = cumulative time at the location on a log scale, Location = Home/Not at Patch (NAP)/Patch1/Patch2/Patch3/Patch4), Sex = Male/Female, State = Fed, 24h-Fasted, 72h-Fasted, 12h-Refed, 1w-Refed)

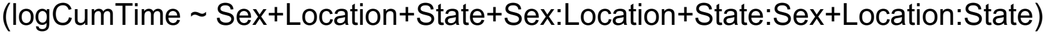

was compared against the reduced model without the Location:State interaction:

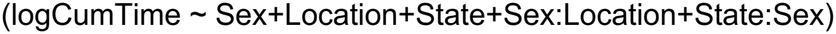

by likelihood-ratio test, separately for each phase. Posttests were computed with estimated marginal means (EMMs) using the emmeans package to examine pairwise contrasts. Multiple testing correction as applied using the False Discovery Rate (BH-FDR) method.

### Metabolic-state regulation of module expression

To test how metabolic state regulates the module vocabulary, we modeled module counts with a negative-binomial generalized linear model (glm.nb, MASS package). A Poisson model showed significant overdispersion (dispersion = 1.15, p = 4.5 x 10-6), so we used the negative-binomial family. The full model includes the main effects and interactions (Count = observed excursion count, Sex = Male/Female, State = Fed, 24h-Fasted, 72h-Fasted, 12h-Refed, 1w-Refed, Module = 39 behavioral modules plus the non-modular class):

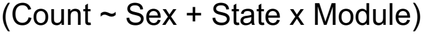

was compared against a reduced model without the interaction:

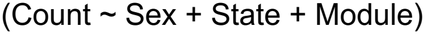

by likelihood-ratio test, separately for each phase. Pairwise state contrasts within each module (10 per module, 400 per phase) were computed with estimated marginal means (EMMs) using the emmeans package to examine pairwise contrasts. Multiple testing correction was applied using the False Discovery Rate (BH-FDR) method.

Modules with a significant increase or decrease in expression in Fed vs. one of the other 4 metabolic states (24h-Fasted, 72h-Fasted, 12h-Refed, 1w-Refed) were tallied. Regulated modules were assigned to three metabolic-memory classes: persistent-trace effects = fasting-induced changes are still present during and after refeeding; refeeding-specific effects = changes specific to refed mice; refeeding-recovered effects = changes that normalize within the refeeding window.

### Custom vision model for pose estimation

We estimated 14 keypoints per frame using a two-stage, multi-frame convolutional network pipeline written in pytorch. A localizer model first finds the mouse in the arena, then a keypoint model estimates all 14 points inside a crop centered on the mouse. Both networks are U-Net-style encoder-decoders built from 3D (time × height × width) convolutions, so each prediction draws on several neighboring video frames.

#### Landmarks and labels

The 14 landmarks are the nose, head center, left and right ears, neck, left, middle and right body, left, middle and right hip, tail base, tail center and tail tip. From previous work, we had around 5000 labeled frames and a simple vision model, which we used as a seed for growing the dataset with model-assisted labeling for this work. The vision model inferred tracks for whole videos, then a script identified keypoints that violated motion and shape heuristics and suggested runs of frames for relabeling. Making small adjustments to mostly-correct labels is much faster than labeling from scratch. In our dataset, grayscale images of mice at low-moderate resolution were often difficult or impossible to manually label without reference to surrounding frames (a mouse might appear as a dark blob with no easily identifiable body parts). For this reason, throughout the model-assisted labeling process, runs of about 5-30 frames were collected and re-labeled together, with a custom DeepLabCut-like GUI that allows the user to quickly tab between frames, using motion to resolve ambiguity. While such labels do not provide the same variety as the same number of randomly sampled frames, they are faster to produce and provide more trustworthy labels for ambiguous frames. This single-frame ambiguity also motivates the use of custom multi-frame models, since simply increasing the model and dataset size will not resolve what even human annotators are unable to. Using this process, we grew the dataset to 19,801 frames from 57 videos: 11,623 from a separate 5xFAD cohort (which uses the same arena and camera setup), 5,367 from 24-h fasted, 1,405 from 72-h fasted and 1,406 from refed sessions. Of these frames, about 80 percent have all 14 keypoints present, while the rest feature a partially occluded mouse that is missing some labels.

In addition to keypoint labels, for each video we label a single frame’s landmark locations (patch centers, tunnel entrance center, and three points spread around the arena walls to define a circle). These labels are used in the vision pipeline to anchor cropping, to convert pixel units to centimeters for analysis, and for computing location occupancy in deepfeats phenovectors.

#### Architecture

Both networks operate on grayscale images, some of which are 512 x 384 pixels, others are 400 by 300. The localizer model takes three frames at a low resolution crop 2.3 arena radii wide, centred on the arena and resized to 128 × 128 pixels. The keypoint network takes 17 frames in a square crop 1.1 arena radii wide, centred on the mouse and resized to 144 × 144 pixels, which is close to the original full resolution image. Inside each network, an initial convolution to 24 features is standardized to zero mean and unit variance per sample and channel before a learned bias is added. This makes both networks largely insensitive to overall brightness and contrast, since our dataset consists of a range of exposure settings.

An encoder block, which uses a shared template for both models, consists of a 5×5 gaussian blur kernel (sigma=1px) and 2×2 downsample, a (possibly 3D) convolution A which increases the feature dimension, a leaky relu activation, and a convolution B which is purely spatial. A 1×1 convolution forms a skip connection from the downsampled input maps to the new feature dimension and is added to the output of convolution B before another leaky relu. Bottleneck blocks also contain two convolutions, one which projects to a (possibly larger) hidden dimension, a leaky relu activation, and another which projects back to the input dimension. A skip connection adds the input and the output of the second convolution before another activation. Decoder blocks consist of a 2×2 bilinear upsampling, concatenation with features from the corresponding encoder block, and a single convolution and activation. A final output head (one channel for the localizer, 14 channels for the keypoint model) outputs feature maps with a convolution and a two-sided leaky-relu clamp to keep the outputs mostly in [0,1].

All activation functions are leaky relu with a negative slope of 0.01. Convolutions pad the spatial dimensions with zeros to preserve the image size, and 3D convolutions have no temporal padding; each 3D convolution shrinks the time dimension by one frame on either side. Whenever skip connections occur between volumes with different temporal widths, the excess frames in the earlier volume are trimmed to match the later one. The shrinking time window allows the model to progressively integrate temporal context into the growing feature channels without having to perform 3d convolutions on the larger volumes later in the network, which is much cheaper than processing the full video volume throughout.

The localizer model (1.58M parameters) has three encoder blocks which perform only 2d convolution, two bottleneck blocks in which a single 3d convolution integrates the three frames and produces a one frame output, then three upsampling and convolution blocks with skip connections to encoder blocks of the same size. The feature depths are 24 for the first convolution, then [32, 64, 128] for the encoder blocks, 128 throughout the bottleneck, and 32 for all decoder blocks. Convolutions are 3×3 throughout, except for one 5×5 convolution in the bottleneck. The target output is a heatmap formed by taking the channel maximum of the same 14 heatmaps used in the keypoint model.

The keypoint model also consists of three encoder blocks, whose first convolutions are 3×3×3, so that the 17-frame window is shrunk to 11 frames before the bottleneck. There are four bottleneck blocks; the first performs two 3D convolutions, the rest have one 3D and one 2D convolution. After the bottleneck, only the center frame persists through three decoder blocks, each with a feature depth of 96.

#### Training

Keypoint labels are converted to heatmaps with a gaussian bump at the correct sub-pixel location (σ = 2 video pixels, rescaled to the crop and to any augmentation zoom). The loss is pixel-wise squared error. Because almost all pixels should output zero, we found smoother training and better results by weighting the heatmap loss with (1 + 10x the target heatmap), so that pixels near the target output are pulled toward 1 more strongly than the rest are pulled toward zero. For the keypoint model, during training only, an additional two frames are included in the input (19 in total), so the output is three frames. This triples the amount of training signal per batch without a comparable increase in the total computation, and is afforded by our consecutive labeled frames. 75 percent of samples are given a random geometric augmentation: 0-360 degree rotation, 0.95-1.05 zoom, and with probability ½, a reflection that also swaps the identity of handed keypoints. Image resampling during this augmentation uses bilinear sampling 75 percent of the time, and nearest-neighbor 25 percent of the time, to add variety in aliasing artifacts. 25 percent of clips are time reversed. A random gamma (0.5 to 1.5) and gain (0.75 to 1.5) are applied before clipping to [0,1]. 75 percent of clips are given noise augmentation at sigma=0.02. For the keypoint network only, random offsets are applied to the crop (sigma=1/20 crop width) to simulate the possible errors in the localization network’s estimates. Both networks were trained with Adam (learning rate 10⁻⁴), with batches of 6 (localizer) or 4 (keypoint network) for about 100k steps (localizer) or 400k steps (keypoint).

#### Inference

Videos are processed in two passes. The localizer network runs in sliding 3-frame windows, and its output heatmap is converted to a set of points using peak finding. The merged heatmap won’t necessarily have 14 distinct peaks, so up to 14 peaks higher than 0.5 are extracted. Any peaks that are more than 40px away from their median x and y position are discarded, and the final output is the midpoint of the bounding box of the remaining points. A coarse cleaning procedure is applied to this midpoint track: gaps smaller than 10 frames are linearly interpolated, larger gaps are assumed to be truly missing and their position is set to the tunnel entrance. Then points further than 25 pixels from a 30-frame gaussian-smoothed track are deleted, and any gaps leftover are linearly interpolated. The localizer model is thus allowed to be quite imprecise while still ensuring the mouse is squarely in the keypoint model’s cropped view. The keypoint model runs in sliding 17-frame windows, each one localized to the center-frame’s midpoint crop.

Landmarks are estimated to sub-pixel precision by finding the peak of each heatmap, extracting a 15×15 pixel window, clamping any negative values and normalizing to form a weighted average of the window’s pixel coordinates. The final coordinates are mapped back into the original pixel space, and the pre-normalized peak height is recorded as the keypoint’s confidence.

#### Weaker single-frame vision models for testing TRACE-net

To test TRACE-net on inputs of varying quality, we trained a family of deliberately weaker, single-frame vision models, like DLC ^106^ or SLEAP ^25^, on labeled training sets of 200, 500, 1,000 and 5,000 frames. They follow the same two-stage design as lightweight top-down trackers such as SLEAP ^25^, but are about 15 times smaller than the primary model. The architecture is more standard than our custom model. Each stage is a small 2D U-Net. A 3 × 3 convolution is followed by three encoder blocks (two 3 × 3 convolutions each, increasing feature depth 1.5x each block) with 3 × 3 max-pooling (stride 2) between levels, and a two-layer bottleneck 1.5 times wider than the deepest encoder level. In the decoder, upsampled features are added to the matching encoder features rather than concatenated, except at full resolution. Activations are plain ReLUs, and outputs are again softly capped at 0 and 1. Labeled frames were grouped into runs of consecutive frames, and whole runs were assigned at random to training, validation and test sets. No run was split across sets, so near-duplicate neighbouring frames never leaked between them. Each training set targeted 200, 500, 1,000 or 5,000 frames; whole-run assignment produced 201, 508, 1,007 and 5,008. The validation set held about 5,000 frames and the rest formed the test set. Targets, loss weighting and augmentation matched the larger models. We used Adam (learning rate 10⁻⁴) with batches of 8, for up to 100 epochs or until validation loss rose above 5 percent of its best value. Inference was performed in the same two-pass process as the larger models.

#### Heuristic keypoint cleaning

Heuristic cleaning removes keypoints that break the mouse’s typical body geometry or jump implausibly between frames. Removed keypoints are left missing, not interpolated. The rules are fit separately to each video, using that video’s own most confident keypoints as the reference for what a normal mouse looks like. The procedure served three roles: (i) as a baseline compared with TRACE-net; (ii) to prepare TRACE-net’s training data, where cleaned tracks from the primary vision model were then synthetically corrupted; and (iii) as the step immediately before TRACE-net inference.

Keypoints below a confidence cut-off are first removed (usually a threshold of 0.5). Keypoints with confidence above the threshold were then used to build per-video reference statistics. Keypoints then “vote” to penalize the implausibility of their neighbors using three types of evidence; (i) Distance between keypoints: for each of the 91 keypoint pairs, we took the 2.5th and 97.5th percentiles of their separation in high-confidence frames. A separation longer than 1.25 times the 97.5th percentile, or shorter than 0.75 times the 2.5th percentile, was penalised in proportion to the excess, expressed as a fraction of the 97.5th percentile. Because an implausible distance implicates both partners, both keypoints in the pair shared the penalty. Because the tail can move more freely with respect to the body, the two distal tail points (tail centre and tip), could be penalised but could not penalise their partners. Each keypoint’s total was divided by 11, the number of other keypoints that can vote against it. (ii) Left–right orientation: for each of the 220 triangles formed by three of the 12 non-tail landmarks, we recorded whether the points ran clockwise or anticlockwise. This is the signed area of a triangle drawn from the two edge directions (unit length) at its first vertex. A triangle was flagged when its orientation was the reverse of its median in high-confidence frames and its signed area differed from that median by more than 0.3. This catches left–right swaps and mirror-image errors that distances alone miss. Each flagged triangle penalised its three keypoints by 1, and each keypoint’s total was divided by 55, the number of triangles it belongs to. (iii) Sudden jumps: for each landmark, we took the 97.5th percentile of frame-to-frame movement among high-confidence detections. A movement larger than 1.5 times this value was penalised in proportion to the excess, as a fraction of that percentile, and the penalty was given to the keypoint in both frames.

The three penalties are summed for each keypoint. In each frame, the keypoint with the highest total was removed if its total was at least 0.05 (in the case of ties, all the offending keypoints are removed). After removing the worst points, penalties are recomputed iteratively, so one bad point cannot condemn its neighbours. This repeats until a round removes nothing, up to 25 rounds. Vectorized numpy code completes cleaning in around 5 seconds for a video with 45k frames.

#### Motif definitions

Motifs were defined from TRACE-net-corrected keypoints in sliding windows of three consecutive frames (120 ms), advanced one frame at a time. The tail center and tail tip were excluded, leaving 12 landmarks per frame and 36 points per window. Each window was described by the Euclidean distances between all pairs of its 36 points, within and across frames (630 distances). Distances do not depend on the animal’s position or heading. Every distance was divided by the window’s mean pairwise distance, removing differences in body size and camera scale. To make features invariant to reflection, so that mirror-image postures such as left and right turns are treated as the same motif, we used orbit pooling. Reflection acts by geometric mirroring (distances are already insensitive to this) but also swapping the identity of each left landmark (ear, body side, hip) with its right counterpart. Under this swap, every distance either maps to itself or exchanges places with exactly one partner distance. Distances that map to themselves were kept unchanged: those between midline landmarks (nose, head centre, neck, mid-body, mid-hip and tail base) and the left–right width of each landmark pair within a frame. Each pair of partner distances was replaced by its sum and the absolute value of its difference. Both values are unchanged by mirroring: the difference captures the degree of left–right asymmetry without remembering its direction. This yields 630 reflection-invariant features, one per original distance, so no information is lost except handedness. Features were standardized to zero mean and unit variance, so that inherently larger distances do not dominate the variance, and principal component analysis was applied. We kept the first 22 components, which explained about 95% of the variance.

For each candidate number of clusters from 2 to 75, we ran 64 repeats of a split-half stability test. In each repeat, three non-overlapping random sets of 96,000 windows were drawn. k-means (k-means++ initialization, best of 16 starts) was fit independently to the first two sets. Both models were then used to label the third set, and agreement between the two labelings was measured with the adjusted Rand index (ARI). An ARI of 1 indicates that two independent clusterings divided the points identically; an ARI of 0 indicates chance-level agreement. We identified local peaks in mean ARI as a function of k and ranked them by how far they rose above the mean of the five surrounding values. The most prominent peak was at k = 21. The final model was fit to all windows with mini-batch k-means (k = 21, ∼7M total points, batches of 128,000, k-means++ with 32 starts). We repeated the fit with 32 random seeds and kept the solution with the lowest within-cluster sum of squares. Every window was then assigned to its nearest centroid, defining 21 motifs.

### Transition structure comparison

To separate sequencing from usage, we compare transition “rules”, defined by odds ratios. For any two previous motifs A and B and two next motifs C and D, the odds ratio is (count of A→C × count of B→D) / (count of A→D × count of B→C). It measures how much more strongly A favours C over D than B does. Changing how often motifs are used rescales whole rows or columns of a transition count table, which leaves every odds ratio unchanged. We compared mice in the fed state to mice in each other state, separated also by phase. For each comparison of (fed + other state), we fit a single “shared rules” model to all the mice in that pool; a single table of transition weights which determine odds ratios, and a separate table for each mouse which shares those odds ratios and also matches that mouse’s incoming and outgoing transition counts. We computed it by iterative proportional fitting ^107^. Each mouse’s predicted table started at 1 for every transition observed in at least one mouse of the comparison, and at 0 otherwise. We then repeated three steps: (1) rescale each row of each mouse’s table to match that mouse’s row total; (2) rescale each column of each mouse’s table to match that mouse’s column total; (3) rescale each transition, by the same factor in every mouse in the two-state pool, so that its sum over mice matches its observed total. Steps 1 and 2 adjust only usage, and step 3 adjusts only the shared rules, so zeros remain zero and all mice keep identical odds ratios. Iteration stopped when no mouse’s predicted row or column total differed from its observed total by more than 10⁻⁶ transitions (at most 1,000 cycles). Fitting usage separately for each mouse, rather than for each state as a whole, is needed because odds ratios are not collapsible ^108^; the odds ratios of a table pooled over mice depend on how usage varies among those mice. Comparing pooled tables would count differences in usage between mice as differences in rules. We measure two test statistics, one for the whole transition tables and another for individual transitions. First, in each of the two states in a comparison, we sum the observed transition tables of all mice in that state, as well as the expected transition tables. The whole-table statistic is the sum over the two states of the G statistic (the sum over transitions of observed x log(observed / expected)), which is zero if observed and expected agree, and greater than zero otherwise. For individual transitions, we computed the compared state’s Pearson residual: (observed − expected) / √expected. A positive residual means the transition occurs more often in the compared state than in fed mice, given usage. Because the model matches each transition’s total over both states exactly, the two states’ departures in counts from expectation are equal and opposite. We tested only transitions with an expected count of at least 5 in the compared state. To generate null distributions for each statistic, we randomly reassigned metabolic state labels to all mice within each two-state pool, keeping group sizes the same. These reassignments give us pseudo fed and pseudo other-state groups, where the whole pool of mice is unchanged, and so are their per-mouse observed and expected tables; for each reassignment into groups, only their group totals change. We generated 10,000 reassignments, and p-values were adjusted by Benjamini–Hochberg correction over the eight whole-table tests, and over all transitions in all eight tables in the cell-wise tests.

### TRACE-net

#### Inputs and outputs

TRACE-net operates on short clips of keypoint tracks rather than on images. Each clip spans T consecutive video frames and P = 14 body landmarks. The network takes two inputs. The first is a coordinate array of shape (T, P, 2), holding the x and y position of every landmark in every frame. The second is a mask of shape (T, P) that marks each landmark as observed (1) or missing (0). Missing landmarks are those below a confidence threshold or removed by heuristic cleaning. Because the network cannot accept empty values, each missing landmark is filled with a placeholder: the body’s center in that frame plus random noise scaled to body size. The mask tells the network which positions are placeholders. TRACE-net returns corrected coordinates of shape (T − 6, P, 2), covering the clip’s central frames: each of its three temporal convolution blocks trims one frame from each end. In our application, we used T = 24 frames during inference, and trained on a mixture of 24 and 32 frame clips.

#### Fourier time embedding

Pairwise frame-time differences *Δt*_r*s*_ are mapped to a 2*M*-dimensional code with *M* learnable log-spaced wavelengths *λ_k_* and phases *φ_k_*:

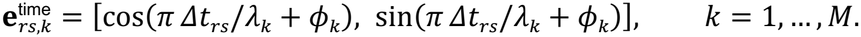

With *M* = *T*_max_/2 = 16 and 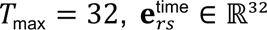. The log parameterization *λ_k_* = exp(*λ̃_k_*) guarantees positivity and yields approximately exponentially spaced wavelengths after initialization. The use of relative time differences between the sender frame s and receiver frame r makes the embeddings time-translation invariant. The time embedding is computed once from the frame indices and re-used by both message-passing blocks.

#### Vector convolution block

The convolution block is the network’s temporally-local operator. It consumes the current keypoint coordinates {**x**_t,*i*_} and a frame embedding {**h***_t_*}, and produces a coordinate correction and an updated frame embedding. For each interior frame *t* ∈ {2,…, *T* − 1}, a window of three consecutive frames *t* + *τ*, *τ* ∈ {−1,0,1} is unfolded. The frame at offset *τ* = 0 is the *receiver* (center) and the three frames together form 3*P* = 42 *sender* slots. For a receiver keypoint *i* at frame *t* and sender keypoint j at offset *τ*, the block computes

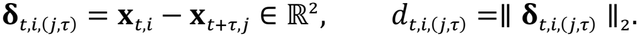

A per-frame length scale is used to make distances unitless:

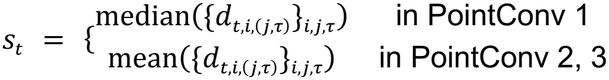

and *d̃_t,i,_*_(j,*τ*)_ = *d_t_*_,*i*,(j,*τ*)_/*s_t_*. Median normalization is used in the first layer because the input may still contain large tracking errors, and we do not want outlying positions to distort the scale estimate–rescaling all distance features into unusual regions of the feature space would introduce nuisance variance. Subsequent layers use mean normalization because it has smoother gradients and the first layer has already had an opportunity to move large errors to more plausible locations. The 588-dimensional distance patch

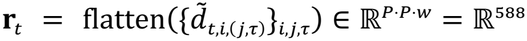

is fully invariant to rigid motions and scalings of the input. Within the window, one triangle in the P x P matrix of distances for the center frame is redundant; for architectural simplicity, we allow this.

The incoming frame embedding (which is just the input mask in the first layer) is also unfolded over *w* = 3 frames and flattened to **g***_t_* ∈ ℝ*^w^ ^d^*_in_. The concatenation [**g***_t_* ∥ **r***_t_*] ∈ ℝ*^w^ ^d^*_in_^+588^ is passed through a two-layer MLP:

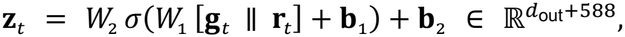

with hidden size 768. The output is split into a new embedding **h**′*_t_* ∈ ℝ*^d^*_out_ and a weight tensor **ω***_t_* ∈ ℝ*^P^*^×*P*w^:

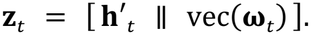

In the final block (PointConv 3), *d*_out_ = ø and only the weight tensor is produced (no new embedding).

A coordinate correction for each center keypoint is obtained as a weighted mean of the (equivariant) difference vectors:

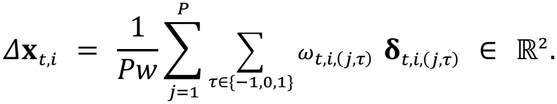

Because the weights **ω***_t_* are pure functions of invariants (distances and embeddings) and the differences **δ** are equivariant, the correction *Δ***x***_t_*_,*i*_ transforms correctly under translations, rotations, and scalings of the input.

Coordinates are updated with a residual:

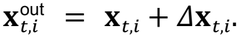

When *d*_in_ = *d*_out_, the new embedding is also a residual update; otherwise it replaces the input (the first block maps from *d*_in_ = *P* = 14 to *d*_out_ = 768). After each block, the embedding is standardized feature-wise to zero mean and unit variance:

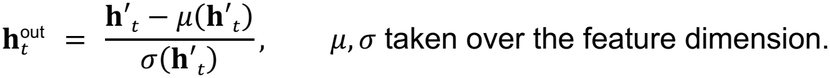

Each convolution block reduces the frame axis by *w* − 1 = 2 frames because only interior centers have a complete *w*-frame window, and no padding is used in this layer type.

#### Message passing block

The message-passing block is the network’s temporally global operator. It couples every pair of frames (*r*, *s*) in the clip through learned receiver and sender projections of the frame embedding, together with within-frame and between-frame geometric features, modulated by the Fourier time embedding. It also produces an updated set of coordinates and new frame embeddings.

Two linear maps project the embedding into receiver and sender spaces:

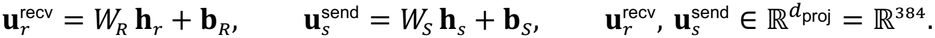

All geometric features are scale-normalized by the grand mean of *within-frame* distances,

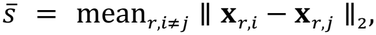

to remove body-size and zoom variation, without being sensitive to the spatial extent of the whole clip due to the mouse’s movement. For a pair of frames (*r*, *s*) the block constructs three distance-feature vectors:

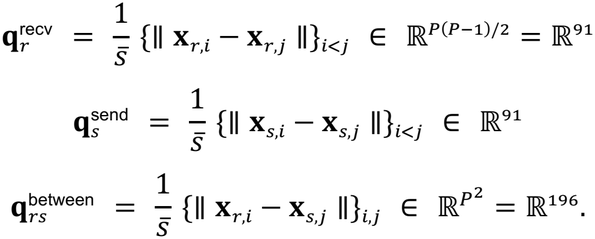

These are the internal distances of each frame and the distances between keypoints of each frame, respectively.

Per pair (*r*, *s*), the block concatenates projected embeddings and distance features,

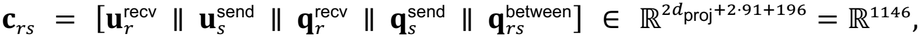

mixes them linearly and applies a feature-wise linear modulation (FiLM) conditioned on the Fourier time embedding:

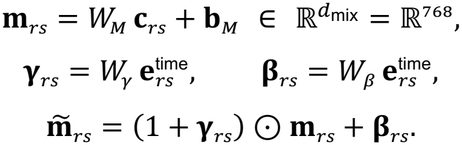

Here ⊙ denotes the element-wise product. FiLM conditioning makes the message computation time-lag-aware: rather than hard-coding how temporal distance should influence communication between frames, the network learns per-channel gain and bias as a function of *Δt*, letting the data determine which features to amplify or suppress at each lag.

A two-layer MLP maps the modulated mix to the combined message tensor,

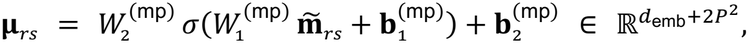

with hidden size 768 and total output dimension *d*_emb_ + 2*P*^2^ = 768 + 392 = 1160. The output is split into an invariant message and a weight tensor for equivariant messages,

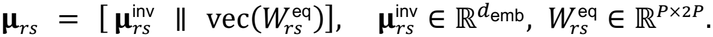

For each receiver frame *r* and receiver keypoint *i*, the block assembles two sets of equivariant difference vectors — the receiver’s intra-frame differences and the between-frame differences to the sender *s* — and concatenates them along the sender-keypoint axis:

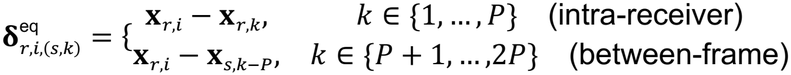

The coordinate correction for receiver (*r*, *i*) is a doubly-averaged weighted sum over senders *s* and sender slots *k*:

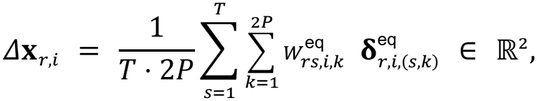

and the coordinate update is a residual: 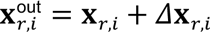

A scalar attention-like weight is produced by a single linear layer applied to the FiLM-gated features and softmaxed over sender frames:

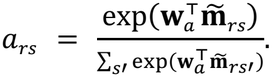

This is not attention in the standard sense (query–key inner product), but projecting the already-computed (*T*, *T*)-shaped gated features to a scalar and applying softmax is inexpensive and gives global context to the per-sender message aggregation.

The invariant update to receiver embedding **h***_r_* is the attention-weighted mean of the invariant messages,

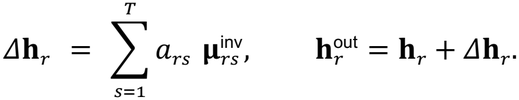

After the block, **h**^out^ is standardized feature-wise. The frame axis is *not* trimmed by a message-passing block.

#### Full network

Let Conv*_l_* denote the *l*-th vector convolution block and MP*_l_* the *l*-th message-passing block. Let *N* denote the feature-wise standardization. With input coordinates **X** ∈ ℝ*^T^*^×*P*×2^ and input mask **M** ∈ {0,1}*^T^*^×*P*^, the forward pass is

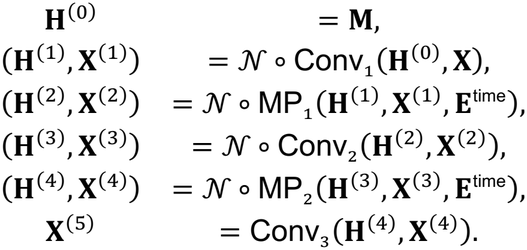

The network returns (**X**^(1)^,…, **X**^(5)^); **X**^(5)^ is the final corrected trajectory. Because each of the three convolution blocks trims 2 frames and the message-passing blocks preserve the frame axis, **X**^(5)^ ∈ ℝ^(*T*–6)×*P*×2^. The first convolution maps the binary mask to a 768-dim embedding (*d*_in_ = *P* = 14, *d*_out_ = 768); the middle blocks maintain *d* = 768; the last block uses *d*_out_ = ø and emits coordinates only. Time embeddings E^time^ are computed once and re-indexed after each convolution trims the frame axis.

#### Handling of missing keypoints

Point deletions are the only class of error for which the network is explicitly informed that an error has occurred. The binary validity mask M is passed as the initial embedding and indicates which keypoints are considered reliable. Keypoints flagged as missing are replaced in the input coordinates with random noise centered on the frame’s center of mass (or, if all points in a frame are missing, on the linearly interpolated center of mass from flanking frames). This randomness ensures the substitute points are not degenerate — they provide a more-than-sufficient basis of *P* distinct 2-D positions from which the network can construct corrected coordinates via weighted sums of difference vectors. When points are truly missing in the training data (as opposed to synthetic deletion augmentation), there is no reliable ground truth target. Those missing points are excluded from the reconstruction loss but are still subject to the smoothness loss terms, so the network is encouraged to produce temporally consistent predictions for them.

At inference time, each frame appears in every overlapping *T*-frame window that contains it. Each window draws an independent realization of random substitutes for the missing points. The final output for each frame is the average over all windows that overlap it, which provides a natural ensemble effect that improves robustness.

TRACE-net always outputs a complete trajectory. However, in our application, in which mice frequently disappear into the arena tunnel, some output frames should be genuinely missing. For this reason, a heuristic rule is applied during inference to determine whether the outputs of TRACE-net should be kept for a particular frame. The average over windows of TRACE-net’s output is not a plain average, but is instead weighted by the fraction of points present in that window’s input. For each frame we accumulate a weighted total for keypoint positions, and a total weight. The final coordinates are the weighted total divided by the total weight. This has the effect of prioritizing contributions that come from more complete observations, and the total weight also provides a score which can be used to determine if the outputs for a given frame should be kept at all: if a frame’s weight total is less than 1.5 (a very low bar, an average of about 3 keypoints present per frame), we set its output to missing. 1.5 is an ad-hoc hyperparameter for inference, and other applications of TRACE-net can use the network’s raw outputs differently. In our application, this threshold is such that TRACE-net can extrapolate somewhat into frames where the mouse is entirely occluded in the tunnel. It should be noted that in our weak vision model tests, those vision outputs often have enough missing points that this inference rule excludes whole frames near excursion boundaries (essentially the opposite of extrapolating beyond them). In applications where an animal is always visible on camera, and for which vision outputs are not overwhelmingly missing, TRACE-net can be expected to output complete trajectories with zero missing points.

#### Data augmentation

The network is trained on the raw output of the upstream vision model, which contains tracking errors at a low but non-negligible rate. A heuristic cleaning pipeline is first applied to the training data: an iterative voting procedure examines pairwise distance statistics, triangle orientation determinants, and teleportation velocities to identify and delete implausible points. This removes their contribution to the training signal. When the network is subsequently trained on this cleaned data, the small number of residual errors that escape heuristic cleaning are further mitigated by the Huber loss, which limits the influence of large residuals on the gradient.

To ensure the network can correct a wide range of realistic errors, aggressive data augmentations are applied during training. The augmentation pipeline — described qualitatively below — applies the following corruptions stochastically to each training clip:

**Half-plane occlusion.** A random line is drawn through a visible keypoint and all points on one side are deleted, simulating partial body occlusion by the arena wall or other structure. Sampled with rejection until the total deletion fraction stays below ∼80%.

**Temporal chunk deletion.** A contiguous block of frames (Poisson-distributed length, *λ* = 3) is selected and all keypoints within it are deleted, simulating temporary tracking loss.

**Isolated point deletion.** Each keypoint-frame is independently deleted with probability 0.05, simulating sporadic low-confidence detections.

**Keypoint identity permutation.** Pairs of keypoints are swapped frame-by-frame, with a weighted probability distribution that emphasizes anatomically symmetric pairs (left/right ears, body sides, hips) and nose–tail-base at 3× the base rate, while down-weighting tail center and tip. Each frame may undergo multiple sequential transpositions (up to 4); transpositions are often reused from previous frames (reuse probability 0.5), creating temporally correlated identity errors that mimic realistic vision-model confusions.

**Isolated reflection.** Random frames have their skeleton reflected about the estimated spinal axis, with left/right keypoint identities swapped accordingly. Reflections may propagate to neighboring frames to produce short contiguous reflected blocks. This axis perpendicular to the spine is also sometimes used. This is meant to mimic occasional vision failures where the entire mouse is estimated backwards (nose and tail base swapped).

**Correlated noise.** Large-amplitude Gaussian noise (scaled to 5–50% of the body’s spatial extent) is added to a random subset of keypoints, with temporal correlations across consecutive frames simulating slowly drifting errors.

**Jitter.** Small uncorrelated Gaussian noise (0–10% of body extent) is added independently to all keypoints.

Identity permutations and reflections are applied before the missing-point mask is computed, so the mask correctly reflects the post-permutation state.

#### Loss

Deep supervision is applied at every one of the five intermediate coordinate outputs **X**^(*l*)^, *l* = 1,…, 5. Let **Y**^(*l*)^ and 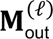 denote the correspondingly trimmed ground-truth coordinates and output validity mask; let *s_b_* denote a per-example pixel scale (animal-size normalization) and let *π_i_* denote per-part loss weights (the nose receives weight 2; body keypoints weight 1; tail center 0.65; tail tip 0.25). The layer loss is the sum of three terms.

##### Huber positional loss

With threshold *τ* = 25/*s_b_* (roughly 10 pixels) and normalized error 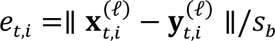

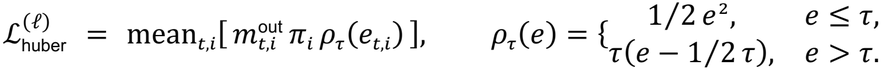

The Huber loss acts as an additional safety net for errors that are not caught by the heuristic cleaning: targets with large residual errors produce gradients that are bounded by *τ*, preventing them from dragging the learned conditional average too far.

##### Skeletal smoothness loss

Let 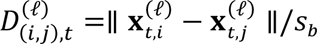. Denoting the first temporal difference by *Δ_t_*, the skeletal smoothness loss penalizes frame-to-frame changes in inter-keypoint distances for selected anatomically linked pairs (hip-to-tail and ear pairs):

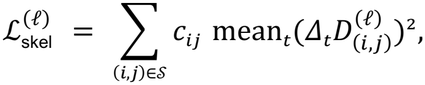

where S includes the hip–tail-base, hip–hip, tail-base–tail-center, and tail-center–tail-tip pairs, with the ear pair receiving a 5× multiplier. In our top-down view, the inter-ear distance is the most stable over time. Enforcing a slowly changing distance is meant to encourage the network’s outputs to be scale consistent across frames, which might be especially difficult when imputing points in frames with no other points present, and given the network’s scale equivariance and local temporal layers.

##### Motion smoothness loss

With per-part acceleration weights *α_i_* (the nose is down-weighted to 0.25, all others to 1),

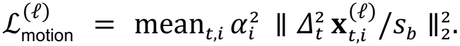

##### Total loss with final-layer emphasis

The three terms are combined with fixed mixing coefficients (*λ*_huber_, *λ*_skel_, *λ*_motion_) = (1, 1/25, 1/50), and all five layers are averaged — with the final layer’s loss given double weight:

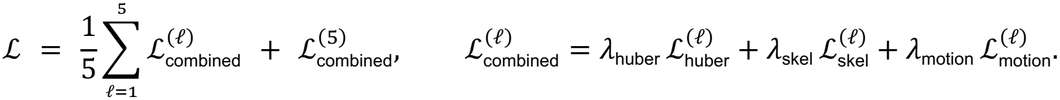

The intermediate coordinate outputs provide deep supervision, but their losses are allowed to compete with the demands of the final layer, whose gradients flow through all intermediate coordinate adjustments. The extra weight on the final layer ensures that the ultimate trajectory quality is prioritized.

### Metabolic-state regulation of motif expression

To test how metabolic state regulates the motif expression, we tallied motif counts for each mouse in each phase and fit negative-binomial generalized linear mixed models (GLMMs) with the glmmTMB package (nbinom2 family). Each model included metabolic state as the predictor of interest, sex as a fixed covariate, and a per-mouse random intercept. State effects were assessed by likelihood-ratio tests comparing the full model against a reduced model without the State × Motif interaction. Pairwise state contrasts were computed with estimated marginal means (emmeans). P-values were corrected for multiple comparisons by the Benjamini-Hochberg false-discovery-rate (BH-FDR) procedure applied across all tests at each level. The full model includes the main effects and interactions (Count = observed motif count, Sex = Male/Female, State = Fed, 24h-Fasted, 72h-Fasted, 12h-Refed, 1w-Refed, Motif = 21 behavioral motifs):

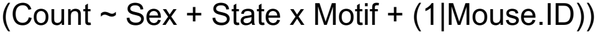

was compared against a reduced model without the interaction:

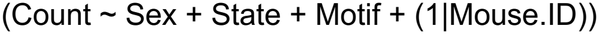

by likelihood-ratio test, separately for each phase. Pairwise state contrasts within each motif were computed with estimated marginal means (EMMs) using the emmeans package to examine pairwise contrasts. Multiple testing correction was applied using the False Discovery Rate (BH-FDR) method.

Motifs with a significant increase or decrease in expression in Fed vs. one of the other 4 metabolic states (24h-Fasted, 72h-Fasted, 12h-Refed, 1w-Refed) were tallied for the Exploration and Foraging phases.

Regulated motifs were assigned to three metabolic-memory classes: persistent-trace effects = fasting-induced changes are still present during and after refeeding; refeeding-specific effects = changes specific to refed mice; refeeding-recovered effects = changes that normalize within the refeeding window.

### Metabolic-state regulation of motif x location expression

Motif expression varies with arena location, so state-dependent changes in where animals spend time could confound apparent regulation of the vocabulary. To separate regulation from occupancy, we refit generalized linear mixed models within five arena zones (Patch 1, Patch 2, Patch 3, Patch 4, and the tunnel zone) across the 5 states and for each phase with an omnibus test. We compared the full model:

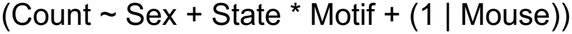

with a reduced model lacking the State × Motif interaction:

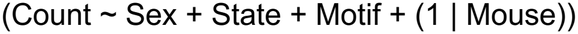

and used a likelihood-ratio test (χ², 80 df). The interaction was significant in every location shown, with all *p* < 2 × 10⁻¹⁶.

From the full model we estimated marginal means for each metabolic state within each motif using the emmeans package in R, averaging over sex. We then tested all ten pairwise comparisons between metabolic states. *P*-values were adjusted for multiple comparisons with the Benjamini–Hochberg false discovery rate procedure across all contrasts in the model. A motif was called significantly regulated at a location if at least one pairwise contrast had an adjusted *p* < 0.05.

#### Heatmap visualization

For each significant motif we computed the mean count per mouse in each metabolic state: total counts divided by the number of mice in that state. Values were row-scaled and displayed with the viridis color scale. Rows were ordered by hierarchical clustering (Euclidean distance, complete linkage); columns follow the fixed metabolic state order.

### Transition non-randomness analysis

To test whether motifs and modules follow ordering rules, we compared the transition structure in the observed sequences against shuffled sequences. For each phase and metabolic state, we counted first-order transitions (each unit followed by the next unit) and normalized the counts into a transition probability matrix. We summarized each matrix by its joint entropy, H = −Σᵢⱼ p(i→j) log p(i→j), where p(i→j) is the share of all transitions that go from unit i to unit j. Lower entropy means that a few transitions account for most of the sequence, so it measures how strongly the order is constrained.

#### Motifs

Motifs occur in runs of consecutive identical frames, lasting from about three frames to more than one hundred. Repeats within a run reflect the physical continuity of movement, not an ordering choice. A frame-level shuffle would break these runs and add many transitions that never occur in real data, which would make the observed data look more ordered than it is. We therefore collapsed each motif stream into runs and counted only transitions between different motifs, excluding self-transitions. To build the null distribution, we shuffled the order of runs within each excursion, keeping each excursion’s motif usage unchanged and allowing no two adjacent runs to share a motif, as in the real data. We repeated this 10,000 times and computed the joint entropy of each shuffled matrix.

#### Modules

For modules, we kept self-transitions, because repeating the same excursion module is itself a foraging choice. We built the null distribution by shuffling module order within each mouse 10,000 times, which keeps each mouse’s module usage unchanged.

#### Statistics

For each test, we computed a one-sided permutation p-value as p = (1 + number of shuffles with entropy ≤ observed) / 10,001. The smallest possible p-value is therefore about 1 × 10⁻⁴. We tested the pooled data (Fig. 6A,B) and each of the ten phase × metabolic state combinations separately for motifs (Fig. S5A) and modules (Fig. S5B). P-values were corrected across the ten combinations (BH-FDR). Because the null keeps how often each unit is used and changes only its order, an entropy below the null shows that the order itself follows rules.

### Within-module motif composition shifts

We first asked if whole module × motif profiles differ across the five metabolic states. Each mouse’s profile is the share of its frames in every module × motif combination. We used a Permanova approach for this analysis:

It uses Bray–Curtis distance,

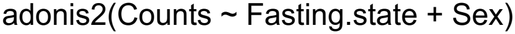

and 999 permutations. Terms are tested in order, so metabolic state is tested first and sex is tested after accounting for it.

We then tested:

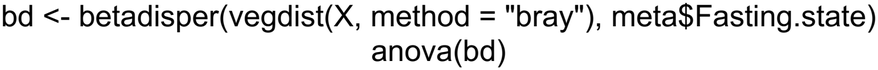

betadisper() checks whether the states differ in spread. If they do, a significant PERMANOVA could reflect spread rather than a real shift in the average profile.

For each module, we fit a negative binomial mixed model (glmmTMB), comparing the full model:

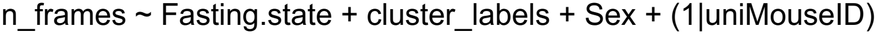

against the reduced model lacking the term for Fasting.state:

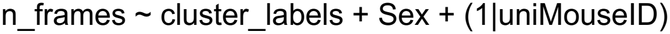

using a likelihood ratio test. P-values were BH-corrected across the modules that fit. Within the significant modules, we tested which motifs change their share with metabolic state. Each module × motif pair gets its own model, testing:

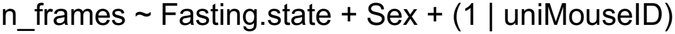

compared against Sex only:

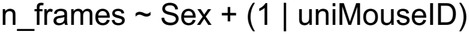

BH correction was applied once across all module x motif tests.

Next, we tested which pairs of metabolic states differ. We used emmeans pairwise contrasts on the response scale, so results are rate ratios.

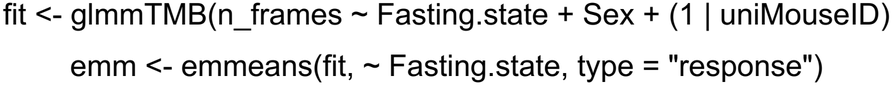

The contrasts are left uncorrected, then one BH correction is applied across all contrasts together.

### Classification of metabolic state from motif and module expression frequency

To test whether behavioral-unit expression predicts metabolic state, we trained ridge-penalized multinomial logistic regression classifiers (glmnet) on per-session expression totals (n = 188 sessions, one per phase from each of 94 mice). Motif features were the total frames spent in each of the 21 motifs in each of 18 arena zones (p = 378); module features were the same for each of the 71 DeepFeats clusters (p = 1,268 after removing constant features); a third model combined both (p = 1,646). Features were standardized, and sex and phase were included as unpenalized covariates in every model. Performance was estimated by 5-fold cross-validation with folds grouped by mouse, so both sessions of a mouse were held out together. The penalty strength λ was selected by cross-validation on the same folds using glmnet’s one-standard-error rule (lambda.1se). We report accuracy, macro F1, weighted F1, and cross-validated McFadden R² relative to a model containing only sex and phase. To measure each feature set’s contribution, we partitioned the combined model’s cross-validated McFadden R² into a unique part for each feature set (the increase in R² when that set is added to a model already containing the other) and a common part (the R² that either set alone could account for; the combined model’s R² minus both unique parts). Models were fit for all five states and for three pooled states: fed, fasted (24 h + 72 h) and refed (12 h + 1 week).

### Behavioral pseudotime analysis

Motif usage in each session was expressed as a composition over the 21 motifs, dividing each motif’s frame count by the total number of labelled frames; frames left unassigned by the classifier were excluded from the composition and retained as a per-session covariate. Compositions were centered log-ratio (CLR) transformed after addition of a pseudo count equal to one frame as a fraction of the median session’s labelled frame count (2.52 × 10⁻⁵).

Exploration and Foraging sessions were analyzed separately and were not pooled. Within each phase, the CLR matrix was standardized per motif with values clipped at 10 standard deviations, reduced to 10 principal components, and used to construct a 15-nearest-neighbour graph and a 10-component diffusion map (Scanpy 1.11.5, random seed 0). No batch correction was applied.

The root was fixed on the 72-hr fasted state. Among the non-trivial diffusion components, the component with the largest absolute deviation from 0.5 of the area under the receiver operating characteristic curve for fed versus 72 h-fasted animals was retained and oriented so that fed animals scored high. The root was defined as the 72 h-fasted session with the lowest score on that component. Diffusion pseudotime was computed from the root and rank-rescaled to a percentile scale running from 0, the most fasted-like session, to 100, the most fed-like. The procedure was repeated with the root placed at the fed extreme, and all positional tests were evaluated on both axes.

Hypotheses concerning the position of the metabolic states along the axis were tested by permutation, with the animal as the unit of analysis. State labels were permuted across the animals of a phase 10,000 times and one-sided p-values computed as (1 + the number of permutations reaching or exceeding the observed statistic) / (10,001). Test statistics were the Kruskal-Wallis H statistic across the five states; Spearman’s rho between pseudotime and an ordinal score for the ordering fed > 24 h > 72 h; min(median fed - median 72 h, median refed - median 72 h), with the two refeeding groups pooled; and, for hypotheses that one state lies strictly between two others, the minimum of the two corresponding median differences. Each statistic was additionally expressed as a z-score relative to its permutation null. All tests were repeated with each contributing animal omitted in turn.

Pseudotime was recomputed with each remaining 72 h-fasted session as root and each resulting ordering compared with the reported one by Spearman correlation. The axis was compared with latency to emerge, which was not used in its construction, by Spearman correlation and by partial Spearman correlation controlling for the unassigned-frame fraction. Associations of the axis with unassigned-frame fraction, trial number, arena and sex were tested by Spearman correlation, Kruskal-Wallis and Mann-Whitney U as appropriate, and the pipeline was repeated from the raw counts using only sessions with at most 25 % unassigned frames. Independently of the diffusion geometry, each animal was projected onto the line in CLR space joining the 72 h-fasted and one-week-refed centroids.

Analyses were performed in Python 3.11.16 with numpy 2.4.6, pandas 2.3.3, scipy 1.17.1, scikit-learn 1.9.0, scanpy 1.11.5, anndata 0.12.19, with a fixed random seed (0) throughout.

### SegmentTransformer: architecture, pre-training, and transfer

We operationalized foraging as a sequence of sustained motif states. Frame-level motif streams were collapsed into segments, each a maximal run of consecutive identical motifs, and represented as a triplet encoding motif identity, arena zone, and duration in frames. A context window of 64 segments spans complete foraging excursions. The SegmentTransformer embeds the three attributes, identity (21 motifs), location (18 arena zones, a finer division than the five zones used in the motif expression analyses), and logarithmically bucketed duration (12 bins spanning 1 to 1,024 frames), into a shared d = 128 representation, which is passed through a 4-layer causal TransformerEncoder (4 attention heads, feedforward dimension 512, dropout 0.2). The model was pre-trained by self-supervised causal next-segment prediction with a duration-weighted cross-entropy loss that up-weights longer segments. Optimization used AdamW (learning rate 3 x 10-4, weight decay 0.01) with a OneCycleLR schedule (10% warmup then cosine decay), a mouse-stratified 80/10/10 train/validation/test split, batch size 64, and 10 epochs. Full hyperparameters are listed in Table S3 and Supplementary Methods.

Against a first-order Markov ceiling of 33.4%, the pre-trained model predicted the next segment with 44.9% top-1 accuracy (persistence baseline 0%). For metabolic-state classification, the pre-trained encoder was fine-tuned on 50-second foraging windows in training mice and tested on held-out mice, and compared against motif-frequency baselines (logistic regression and a multilayer perceptron); we report a 3-class discrimination (fed, 72-hour fasted, 1-week refed) at 88.1% accuracy and a 5-class discrimination at 57.9%.

### Distance Travelled and Food Consumed Regression

To test whether module or motif expression is associated with foraging outcomes, we counted each motif and module for each mouse in each phase and related these counts to the mouse’s total distance traveled and total food consumed. For each outcome and phase, we first ran an omnibus test across all units. A negative binomial mixed model (glmmTMB, nbinom2) with unit count as the response,

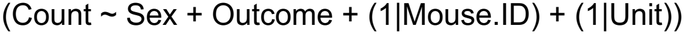

was compared by likelihood-ratio test with a reduced model lacking the Outcome term:

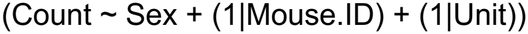

The random effect for Unit lets each motif or module have its own baseline count. We then fit a negative binomial GLM for each motif and module separately,

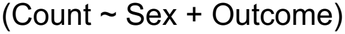

and compared it by likelihood-ratio test with the reduced model:

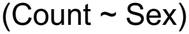

P-values were corrected by the Benjamini–Hochberg procedure across all units within each phase. A positive coefficient means that mice that traveled farther, or ate more, expressed that unit more often. This identifies which behavioral units are tied to energy spent and food gained.

Results for both outcomes and both phases are shown together in two plots (**Fig. S6**). In the heatmap, rows are motifs and modules (sorted within each group by mean −log10 P), columns are the four outcome × phase combinations, color shows −log10 of the BH-corrected P, and asterisks mark P < 0.05. The dot plot uses the same layout. Dot color shows the negative binomial coefficient (blue, negative; red, positive), dot size shows −log10 of the BH-corrected P, and a grey ring marks significant units.

### Statistics, software, and data and code availability

#### Statistics

Group comparisons used the models described in each section and see **Table S1** for all GLM models. Multiple comparisons were controlled by the Benjamini-Hochberg false-discovery-rate procedure applied within each analysis level, and significance was assessed at FDR < 0.05 unless otherwise stated. Cross-validation held entire mice out per fold to prevent leakage between training and test sets.

#### Software

Mixed and generalized linear models were fit in R with glmmTMB, MASS (glm.nb), and emmeans; excursion clustering used the DeepFeats package with Ward.D2 dynamic tree cutting. Classification, cross-validation, and the SegmentTransformer were implemented in Python with scikit-learn and PyTorch (v2.9.1), with scipy for nonparametric tests and umap-learn and PHATE for embedding.

## Acknowledgements

We thank all members of the Gregg Lab for commenting on the manuscript and support.

## Author Contributions

Conceptualization: J.E, C.G.; Methodology: J.E., P.M.C., C.S.H., C.G.; Investigation: J.E., S.S., R.S., C.S.H.; Visualization: J.E., C.S.H., P.M.C., C.G.; Funding acquisition: C.G.; Project administration: C.G.; Supervision: C.G.; Writing – original draft: J.E., C.S.H., C.G.; Writing – review & editing: J.E., C.S.H., S.S., P.M.C., J.D.G.M., M.S., C.G.

## Data and code availability

The EthoTools Toolkit and Code is freely available for academic use under a PolyForm Noncommercial License 1.0.0: https://github.com/gregglab-org/ethology-toolkit. All raw behavior video data is freely available upon request.

