## Supplementary materials for "A computational ethology toolkit reveals fasting and recovery reorganize behavioral units of naturalistic foraging"

### Supplementary Information

#### Supplementary Figures and Legends

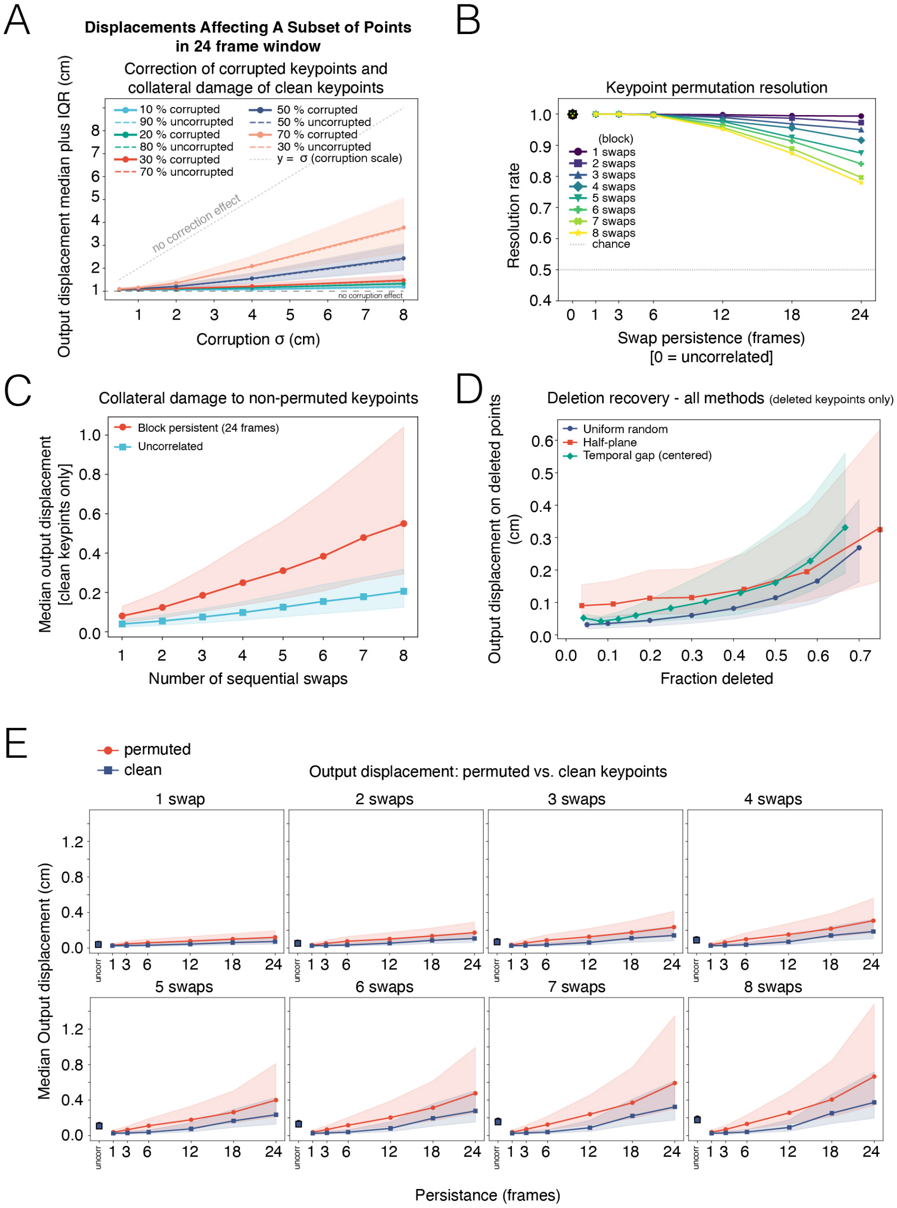


**Figure S1. TRACE-net robustness to keypoint jitter, permutation, and deletion.** *Related to Figure 2.*

**(A)** Output displacement (median ± IQR) versus input displacement (corruption) $\sigma$ (0–8 cm) applied to 10% to 70% of keypoints (five colored curves). In each frame, a new random subset of fraction × 14 keypoints (any of the 14) gets large, independent 2D Gaussian displacement with $\sigma$ = 0.5, 1, 2, 4 or 8 cm. n=2,000 clips per (fraction × $\sigma$)

condition, 25 conditions. Solid lines show median output displacement of corrupted keypoints; dashed lines show uncorrupted keypoints in the same clips (collateral damage). Shading is the IQR. The grey dotted line is $y = \sigma$, the scale of input displacements.

**(B)** Keypoint-permutation resolution rate versus swap persistence (0–24 frames) for 1–8 sequential swaps. Block-persistent permutations are performed (1–8 swaps, persistence 1/3/6/12/18/24 frames), plus an uncorrelated mode in which every frame gets its own independent permutation with the same number of swaps. The uncorrelated mode is plotted at (0). The resolution rate is the fraction of permuted keypoint-frames resolved; the dotted line marks 0.5 (chance). n=2,000 clips per condition.

**(C)** Collateral effect on non-permuted keypoints under persistent (all 24 frames) versus uncorrelated (per frame) permutation corruptions. Permutations range from 1–8 sequential swaps. Median output displacement of non-permuted keypoints against number of swaps under persistent (red) and uncorrelated (blue) permutation, with IQR shading.

**(D)** Deleted keypoint recovery. Uniform random (blue): each keypoint-frame is deleted independently with p = 0.05, 0.1, 0.2 - 0.7. The x-axis shows nominal p. Half-plane (red): one random line through a random keypoint position, fixed for the clip, deletes every point on one side (1–80% of points). Results are binned by the actual fraction deleted. Temporal gap, centered (green): all 14 keypoints are deleted for 1, 2, 3, 4, 6, 8, 10, 12, 14 or 16 consecutive frames in the middle of the clip. The x-axis shows (gap size / 24). n= 2,000 clips per level or condition (2,000 clips total for half-plane). Y-axis is output displacement (the distance between the corrected point and where it was before corruption) on deleted keypoints only (median with IQR shading).

**(E)** Same data as (A), with one panel per swap count (1–8). Median output displacement against persistence for permuted keypoints (red) and non-permuted keypoints in the same clips (blue), with IQR shading “uncorr” is the uncorrelated mode (black outline).

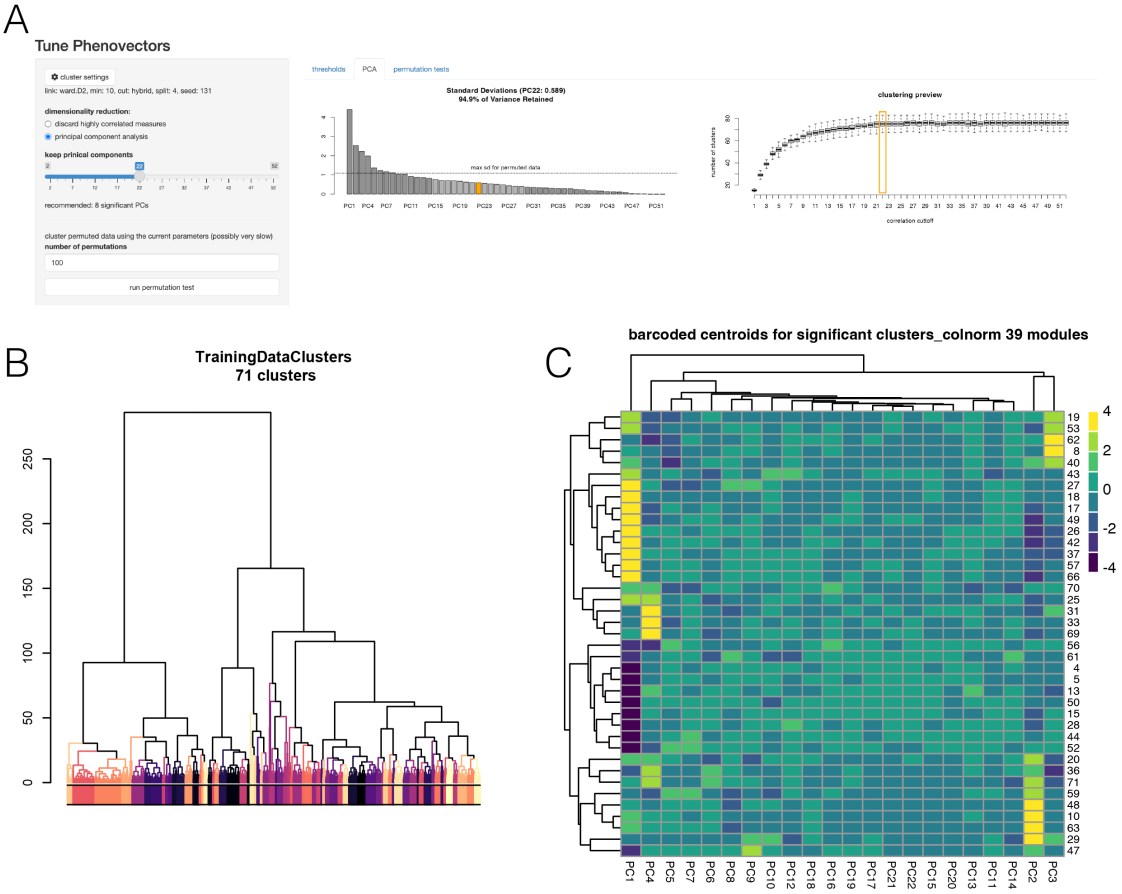


**Figure S2. DeepFeats pipeline: phenovector tuning, training dendrogram, and significant-module identification.** *Related to Figure 3.*

**(A)** DeepFeats tuning interface. Cluster settings (Ward.D2 linkage, minimum cluster size 10, hybrid tree cut, split depth, seed 131); dimensionality-reduction options (discard highly correlated measures or PCA); PCA scree plot (variance retained per component, cutoff at 94.9% against permuted data); and a cluster-count preview versus correlation cutoff with the selected knee marked.

**(B)** Training-partition dendrogram: Ward.D2 linkage with dynamic tree cut (deepSplit = 4) on the 22-principal-component phenovector space, identifying 71 candidate clusters; colored leaves denote cluster identity.

**(C)** Centroid heatmap of significant modules, 39 modules × 22 retained principal components; color encodes the per-module component centroid.

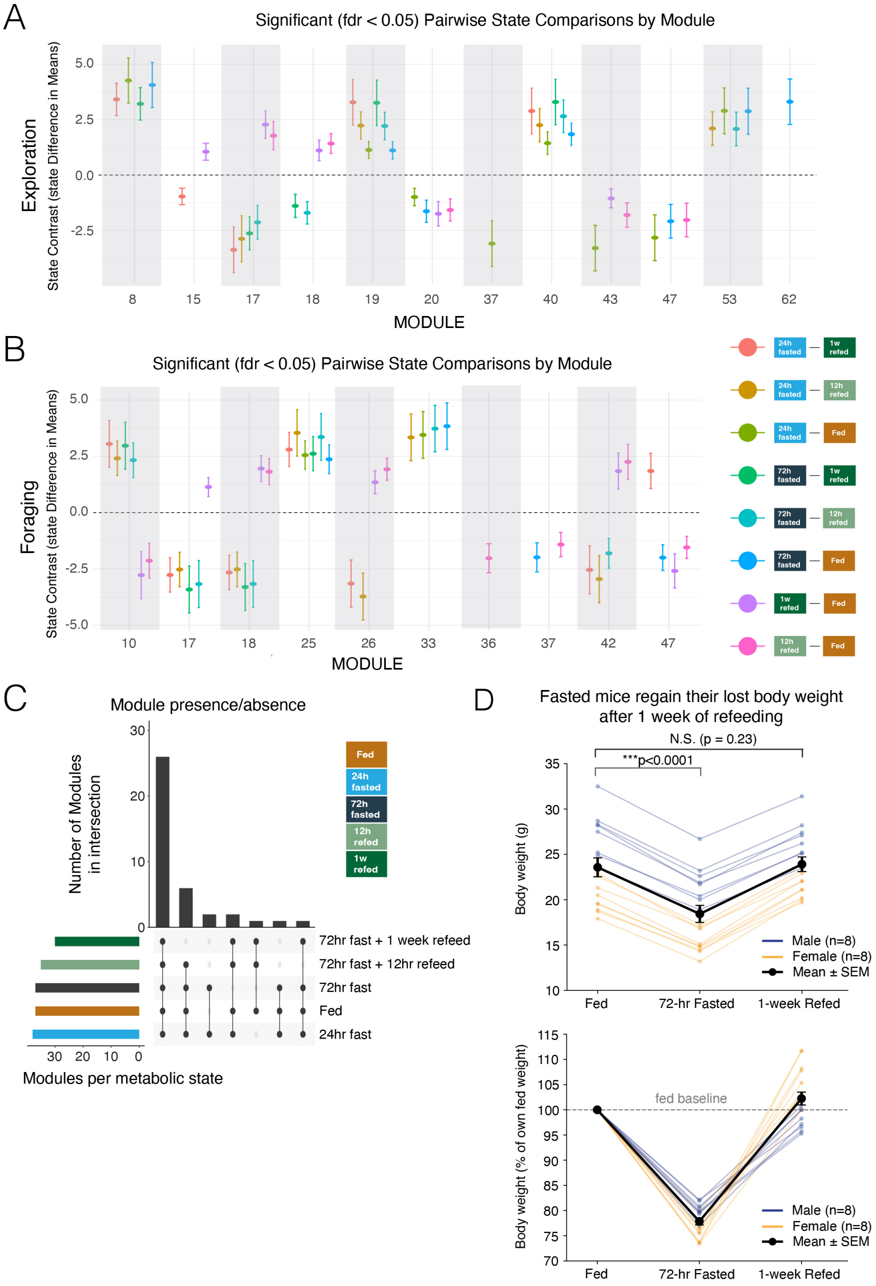


**Figure S3. Module pairwise state contrasts and vocabulary state-dependence.** *Related to Figure 3.*

**(A)** Significant (BH-FDR < 0.05) pairwise state comparisons by module, Exploration phase: 12 modules with at least one significant contrast (x-axis) against state contrast (difference in means, y-axis); each point is one of eight pairwise state comparisons (color key at right).

**(B)** Same layout, Foraging phase: 10 modules with at least one significant contrast.

**(C)** Module presence/absence across the five metabolic states: 26 modules are present in all five states, and 13 modules drop out of at least one state.

**(D) Body weight returns to fed levels after one week of refeeding. (Top)** Body weight (g) of individual mice in fed, 72-hour fasted, 1-week refed states. Lines show individual mice (blue, males, $n = 8$; orange, females, $n = 8$), and black points show the mean ± SEM. **(Bottom)** The same data as a percentage of each mouse's own fed weight (dashed line, fed baseline). All comparisons used two-tailed paired t-tests ($n = 17$ mice).

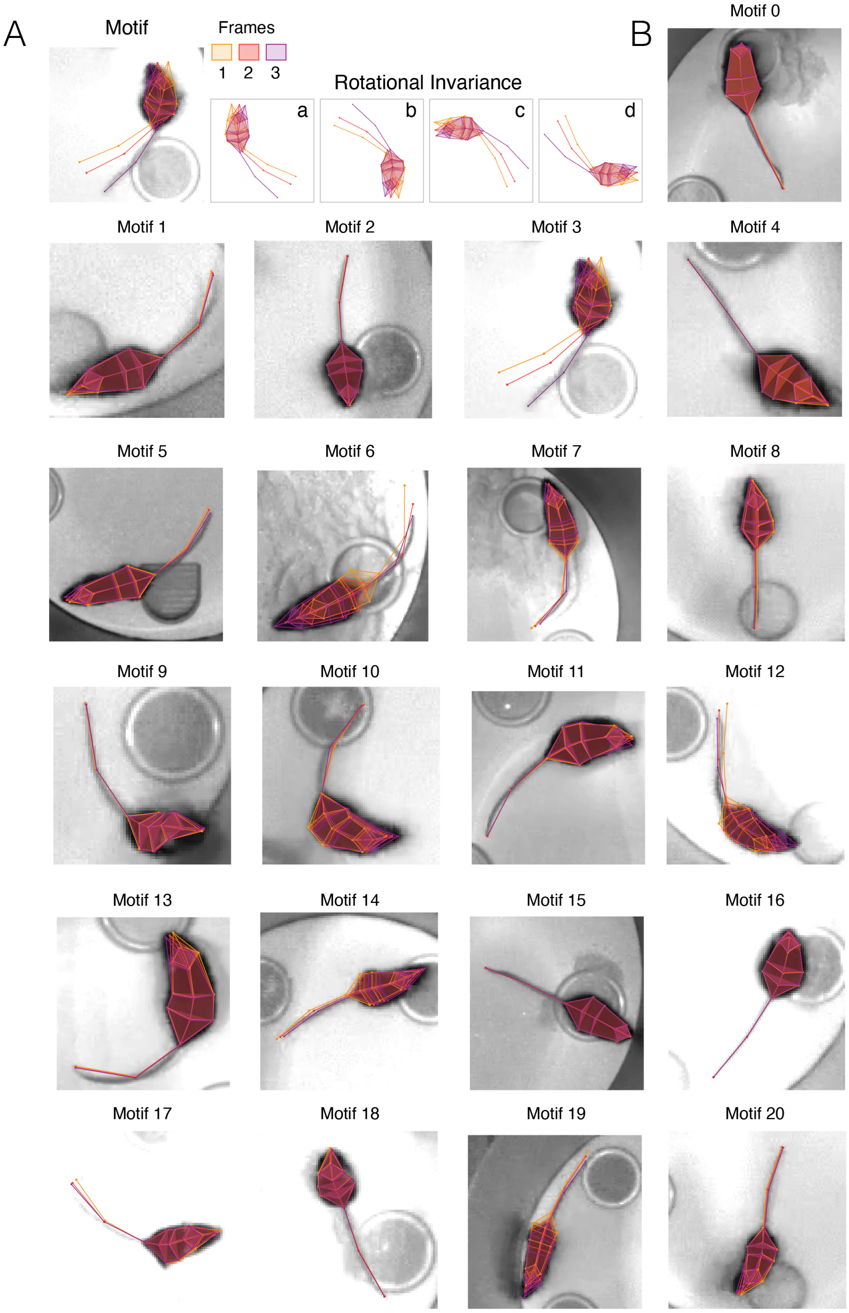


**Figure S4. Motif icon atlas and rotational invariance.** *Related to Figure 4.*

**(A)** Rotational-invariance control. The same 120-ms motif feature vector rendered from four arena-frame rotations of the input pose; all four yield the same k-means cluster assignment, confirming that the feature construction (pairwise distances across 12 landmarks (2 tail points omitted) × 3 frames) is invariant to translation, rotation, scale, and reflection.

**(B)** Atlas of the 21 motif types (motif-0 to motif-20) from k-means clustering at $k = 21$ (Fig. 4A). Each icon is a three-frame overlay of the canonical pose sequence for that cluster, frames 1/2/3 colored orange/red/purple.

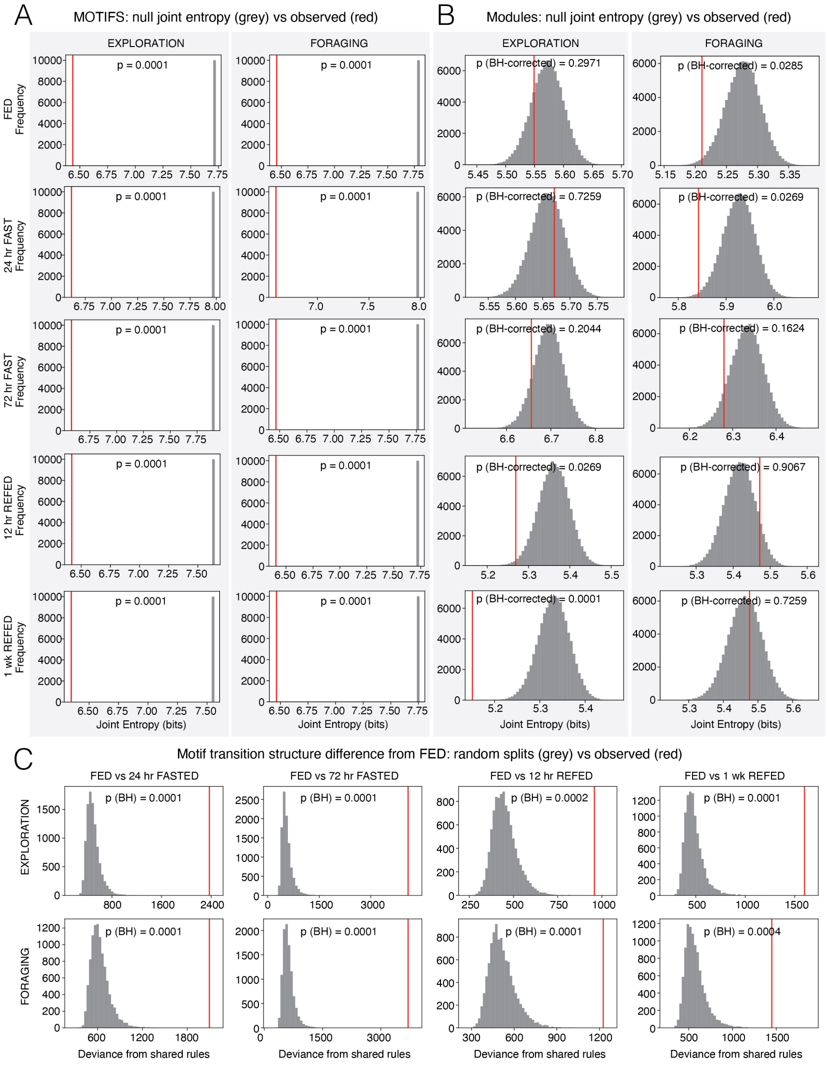


**Figure S5. Motif and Module transition analyses across metabolic states show non-random ordering of motif and module sequences.** *Related to Figure 6.*

**(A and B)** Histograms compare the observed joint entropy of the transition probability matrix to the joint entropies measured from a null distribution in which runs of motifs (A) are shuffled (Motifs: 10,000 times), destroying first-order transition structure but preserving the marginal distribution of motif expression. Shuffled sequences in the null are formed by iteratively swapping pairs of motifs while ensuring that no self-transitions occur, as in the real run-level data. Motifs are not swapped across excursion boundaries.

For modules (B): Histograms compare the observed joint entropy of the transition probability matrix to the joint entropies measured from a null formed from random shuffles (Modules: 100,000 times) of module sequences. For modules, self-transitions are allowed.

**(C)** Plots show the aggregate transition structure comparison between states. Each panel compares fed mice with mice in one other state within one phase. The same model fitting and state label permutation procedure is applied as in the cell-wise comparison in figure 6C. Grey histograms show the Deviance from shared rules after 10,000 random reassignments of state labels among the mice in the compared groups, which leaves the fitted model unchanged. Red lines mark the observed value, which lies beyond the null in every comparison ($p \leq 0.0004$, Benjamini–Hochberg corrected across the eight comparisons)

A

$f_0$: OutcomeCount ~ Sex + (1|MouseID_Sex_State) + (1|OutcomeIdentity)
$f_1$: OutcomeCount ~ Sex + Predictor + (1|MouseID_Sex_State) + (1|OutcomeIdentity)

| | Outcome | Phase | n_mice | Chisq | df | LRT_p | LRT_p_BH | |
|---|---|---|---|---|---|---|---|---|
| **Food Consumed** | Module (39) | Exploration | 73 | 3.8601 | 1 | 0.049447 | 0.098894 | ns |
| | | Foraging | | 2.5798 | 1 | 0.108235 | 0.144313 | ns |
| | Motif (21) | Exploration | | 0.2831 | 1 | 0.594702 | 0.594702 | ns |
| | | Foraging | | 14.3924 | 1 | 0.000148 | **0.000592** | *** |
| **Distance** | Module (39) | Exploration | 94 | 29.3165 | 1 | 0 | **<0.0001** | *** |
| | | Foraging | | 1.7917 | 1 | 0.180725 | 0.180725 | ns |
| | Motif (21) | Exploration | | 97.9457 | 1 | 0 | **<0.0001** | *** |
| | | Foraging | | 92.5281 | 1 | 0 | **<0.0001** | *** |

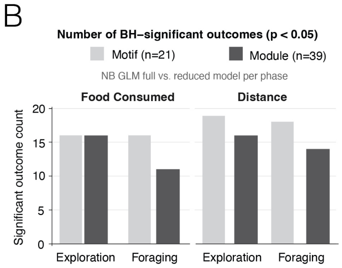


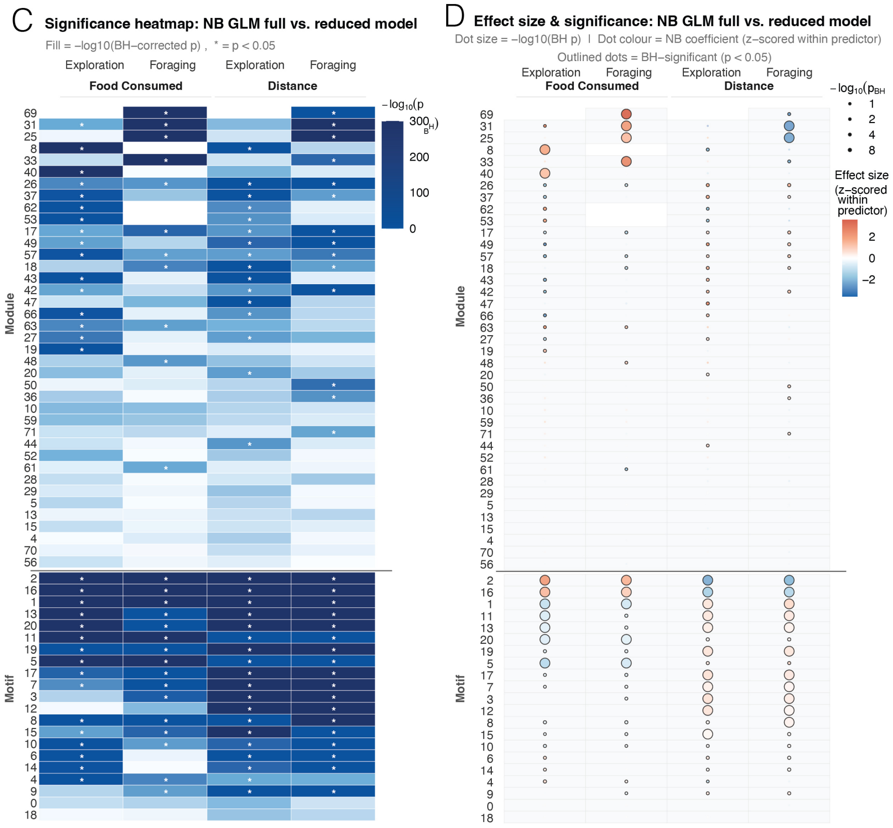


**Figure S6. Motif and module expression predict foraging output: food consumed and distance traveled.** *Related to Figure 8.*

**(A)** Outcome-regression specification: negative-binomial GLMs for two outcomes (food consumed, distance) for two phases and two predictor vocabularies (module, motif). $n = 73$ for food consumed, $n = 94$ for distance.

**(B)** Number of BH-significant ($p < 0.05$) per-predictor outcomes, comparing motifs ($n = 21$) and modules ($n = 39$) across the four outcome × phase cells.

**(C)** Significance heatmap of per-predictor regressions: rows, module identity (39) then motif identity (21); columns, food consumed (Exploration, Foraging) and distance (Exploration, Foraging); color encodes $-\log_{10}$(BH-corrected p); asterisks mark BH-FDR $< 0.05$. $n = 94$ mice (distance); $n = 73$ (food consumed).

**(D)** Effect-size dot plot, same rows and columns as in C: dot size encodes $-\log_{10}$(BH-corrected p), color encodes the NB coefficient z-scored within predictor (red, positive; blue, negative); outlined dots are BH-FDR $< 0.05$. $n = 94$ mice (distance); $n = 73$ (food consumed). Negative-binomial GLMM with per-mouse random intercepts; full-versus-reduced-model LRT with BH-FDR correction. *BH-FDR $< 0.05$; **$< 0.01$; ***$< 0.001$.

### Supplementary Tables

#### Table S1. TRACE-net and SegmentTransformer hyperparameters.

##### TRACE-net

| Parameter | Value |
| --- | --- |
| Tracked landmarks (P) | 14 |
| Correction window (T) | 24 frames (up to 32 during training) |
| Input branches | equivariant (xy coordinates); invariant (validity mask, Fourier dT embedding) |
| Architecture | 3 vector-convolution + 2 message-passing blocks, alternating; deep supervision |
| Embedding dimension (d_emb) | 768 |
| Vector-conv block window (w) | 3 frames |
| MLP hidden dimension | 768 |
| Sender/receiver projection (d_proj) | 384 |
| FiLM mix dimension (d_mix) | 768 |
| Fourier time embedding | M = 16 log-spaced wavelengths (32-dim) |
| Deep supervision | 5 coordinate outputs (final layer weighted x2) |
| Loss | Huber (~10 px) + skeletal-smoothness + motion-smoothness; coefficients (1, 1/25, 1/50) |
| Output tensor shape | (T-6, 14, 2) |
| Equivariance | translation, rotation, uniform scale (not reflection) |

#### SegmentTransformer

| Parameter | Value |
| --- | --- |
| Segment definition | maximal run of consecutive identical motifs |
| Token attributes | motif identity, arena zone, duration (frames) |
| Context window | 64 segments |
| Embedding dimension (d) | 128 |
| Duration bins | 12, log-bucketed (1–1,024 frames) |
| Encoder layers | 4 (causal) |
| Attention heads | 4 |
| Feed-forward dimension | 512 |
| Dropout | 0.2 |
| Pre-training objective | self-supervised next-segment prediction |
| Loss | duration-weighted cross-entropy |
| Data split | mouse-level (no test-mouse sequences in pre-training or classifier training) |
| Markov-1 ceiling (reference) | 33.4% |

#### Supplementary Methods

##### 1. TRACE-net trajectory correction

TRACE-net (TRAjectory Correction with Equivariance network) cleans up keypoint tracks after any per-frame vision model (for example, a U-Net detector) has run. It works on keypoint coordinates, not image pixels, so it can follow any tracker. Each animal is represented by $P = 14$ landmarks; landmark $i$ in frame $t$ has position $x_{t,i}$ in $R^2$ and a binary validity mask $m_{t,i}$. The network reads a window of $T$ frames ($T = 24$, up to 32 during training) through two branches. An equivariant branch carries the landmark coordinates, so shifting, rotating or scaling the input shifts, rotates or scales the output the same way. An invariant branch carries the validity mask and a Fourier embedding of the time between frames. The network returns corrected coordinates of shape $(T-6, 14, 2)$. For each landmark, TRACE-net predicts its conditional average position given the rest of the skeleton, independent of the animal’s position, heading and size, so a single wrong point is corrected from the geometry of the remaining landmarks. This means TRACE-net can fix missing and wrong keypoints with any tracker, and it treats the animal the same way anywhere in the arena and at any heading.

Lightning Pose [1] improves the vision model itself. During training it penalizes implausible outputs using a temporal smoothness prior, a low-dimensional linear pose model and, when available, agreement across camera views, and passes these penalties back to the vision model. TRACE-net acts at a later stage, cleaning up errors that remain after the vision model has run, a role closer to Lightning Pose’s Kalman smoothing step. The two can therefore be used together: Lightning Pose makes the vision outputs more reliable, and TRACE-net corrects what remains. TRACE-net is not trained end to end with the vision model, which is a strength of Lightning Pose, though TRACE-net’s outputs could be used to retrain the vision model in an iterative loop. Lightning Pose’s penalties also have limits. The temporal penalty requires a user-set threshold for jumps between frames, and that threshold must be high enough not to penalize real fast movements. Errors below it go uncorrected, and such errors occur: a left-right ear swap that persists across frames, or a misplaced point that moves fewer pixels than a fast dart of the head. The linear pose model also ignores errors below a threshold, and it does not account for position, heading and size, which explain much of the variation in a freely moving animal’s pose. TRACE-net instead uses a nonlinear model of plausible poses and trajectories and draws on all spatial and temporal evidence in the window. It can therefore penalize small errors while keeping large, real movements at any orientation and scale. For users, this means TRACE-net catches the small, persistent errors that threshold-based checks miss, and it adds to a Lightning Pose pipeline without replacing any part of it.

Deep Imputation for Skeleton Data (DISK, [2]) is the closest existing method in purpose. Like TRACE-net, it works on keypoint coordinates alone, independent of the upstream tracker, and it is trained without extra labels by adding artificial errors to complete segments of tracking data. The two differ in scope and in how they handle body orientation. DISK is built for imputation: it fills in keypoints flagged as missing, and a switch augmentation during training makes it more robust to swapped keypoints. TRACE-net fills in missing keypoints and also corrects keypoints that are present but wrong (jitter, displaced points, identity swaps and reflections) without being told which keypoints are in error, including swaps that persist across its full context window. For orientation, DISK rotates and rescales each input sequence to a single canonical heading estimated from the data. That alignment will fail when the keypoints used to compute it are missing or wrong. And because an animal turns during a sequence, large parts of it sit at headings and positions far from the global alignment, which then offers those parts no stability. TRACE-net avoids both problems by building equivariance into the architecture, including local equivariance in the temporally local layer. The practical result is that TRACE-net corrects wrong keypoints, not only missing ones, its corrections do not depend on an alignment step that tracking errors can themselves throw off, and it requires less training and augmentation to perform effectively.

#### TRACE-net Summary:

**Architecture.** The network alternates three vector-convolution blocks with two message-passing blocks (Conv, MP, Conv, MP, Conv), and supervises the coordinate output of all five blocks (deep supervision). Internal features use an embedding dimension $d_{emb} = 768$, and the block MLPs use a hidden size of 768. Every coordinate update is written as a weighted sum of pairwise landmark difference vectors.

**Vector-convolution block.** For each interior frame the block unfolds a $w = 3$ frame window (offsets tau in {-1, 0, +1}); the centre frame is the receiver and the $3P = 42$ landmark slots are senders. It forms pairwise difference vectors $delta_{t,i,(j,tau)} = x_{t,i} - x_{t+tau,j}$ and their norms, normalizes the norms by a per-frame length scale $s_t$ (median in the first block, mean thereafter) to give a 588-dimensional invariant distance patch, concatenates the unfolded frame embedding, and passes the result through a two-layer MLP (hidden 768) that outputs an updated frame embedding and a weight tensor $omega_t$. The coordinate correction is the weighted mean $dx_{t,i} = (1/Pw) sum_{j,tau} omega_{t,i,(j,tau)} delta_{t,i,(j,tau)}$, applied as a residual. Each block trims one frame at each end.

**Message-passing block.** This couples every pair of frames (r, s) in the window. The frame embedding is projected into receiver and sender spaces ($d_{proj} = 384$); within-frame and between-frame inter-landmark distances (91, 91, and 196 values), scale-normalized by the grand-mean within-frame distance, are concatenated with the projections, mixed linearly to $d_{mix} = 768$, and modulated by feature-wise linear modulation (FiLM) conditioned on the Fourier time embedding: $m_tilde_{rs} = (1 + gamma_{rs}) (elementwise) m_{rs} + beta_{rs}$. A two-layer MLP (hidden 768) then emits an invariant message and an equivariant weight tensor. The coordinate correction for a receiver landmark is a doubly-averaged weighted sum of intra-frame and between-frame difference vectors over all sender frames and slots, applied as a residual; the embedding update is an attention-weighted mean of the invariant messages, the weights $a_{rs}$ obtained by softmax over sender frames. The frame axis is not trimmed.

**Fourier time embedding.** Signed inter-frame time differences $dT_{rs} = s - r$ are mapped to a 32-dimensional invariant code with $M = 16$ learnable log-spaced wavelengths $lambda_k$ and phases $phi_k$: $e_{rs,k} = [cos(pi dT_{rs}/lambda_k + phi_k), sin(pi dT_{rs}/lambda_k + phi_k)]$. The code is computed once and reused by both message-passing blocks, so the network learns how temporal lag modulates communication between frames rather than fixing it by hand.

**Missing keypoints.** Landmarks flagged invalid are replaced in the input with random positions centred on the frame centre of mass (or the interpolated centre of mass from flanking frames when an entire frame is missing), giving the network a non-degenerate basis from which to reconstruct them. Truly missing landmarks are excluded from the positional loss but retained in the smoothness terms. At inference each frame is scored in every overlapping T-frame window, each with an independent draw of substitute positions, and the outputs are averaged.

**Data augmentation.** Training clips are first cleaned by an iterative voting procedure over pairwise-distance statistics, triangle-orientation determinants, and teleportation velocities, then corrupted stochastically to span realistic upstream errors: half-plane occlusions, temporal chunk deletions (Poisson length, lambda = 3), isolated point deletions ($p = 0.05$ per landmark-frame), anatomically weighted keypoint identity permutations, isolated skeletal reflections, temporally correlated large-amplitude noise (5-50% of body extent), and per-landmark jitter (0-10% of body extent). Identity permutations and reflections are applied before the validity mask is computed. Exact parameters are specified in the released training code.

**Loss.** All five coordinate outputs are supervised. Each layer loss combines a Huber positional term (threshold ~10 px; per-part weights nose 2, body 1, tail-centre 0.65, tail-tip 0.25), a skeletal-smoothness term penalizing frame-to-frame change in selected inter-landmark distances (hip-tail-base, hip-hip, tail-base-tail-centre, tail-centre-tail-tip, with a 5x weight on the inter-ear distance), and a motion-smoothness term penalizing per-landmark acceleration (nose down-weighted to 0.25). The three terms are combined with fixed coefficients (1, 1/25, 1/50) and averaged across the five layers, with the final layer given double weight.

**Equivariance.** Because every scalar feature entering an MLP is a ratio of distances normalized by a co-scaling length scale, and every coordinate update is a weighted sum of difference vectors, TRACE-net is exactly equivariant under the orientation-preserving 2-D similarity group: for any translation, rotation, and uniform scaling g, embeddings are invariant and corrected coordinates satisfy TRACE-net(g.X) = g.TRACE-net(X). It is deliberately not reflection-equivariant, since a true mirror of the skeleton must also swap left/right landmark identities; a full reflection within a 24-frame clip is vanishingly rare, and partial reflections are corrected as identity errors (Fig. S1).

#### 2. SegmentTransformer architecture and training

We introduce SegmentTransformer to decode internal metabolic states from random sequences of freely behaving mice. Frame-level motif streams were collapsed into segments, defined as maximal runs of consecutive identical motifs. Each segment is a triplet encoding motif identity, arena zone, and duration in frames. A context window of 64 segments spans complete foraging excursions.

The SegmentTransformer embeds the three segment attributes, identity, location, and logarithmically bucketed duration (12 bins spanning 1–1,024 frames), into a shared $d = 128$ representation. This representation is passed through a 4-layer causal TransformerEncoder (4 attention heads, feed-forward dimension 512, dropout 0.2). The model is pre-trained by self-supervised next-segment prediction using a duration-weighted cross-entropy loss, so that longer, more behaviorally sustained segments contribute proportionally to the objective. Animals were partitioned at the mouse level, so no sequence from a test mouse contributed to pre-training or to any downstream classifier training.

For metabolic-state classification, the pre-trained encoder was fine-tuned on labeled foraging windows (main Methods). The persistence baseline used for pre-training benchmarking is 0% accurate by construction, since consecutive segments always differ by definition, and the first-order Markov ceiling (33.4%) is the maximum accuracy attainable from a single step of context.


1. Biderman D, Whiteway MR, Hurwitz C, et al. Lightning Pose: improved animal pose estimation via semi-supervised learning, Bayesian ensembling and cloud-native open-source tools. *Nat Methods*. 2024;21(7):1316-1328. doi:10.1038/s41592-024-02319-1

2. Rose F, Michaluk M, Blindauer T, et al. Deep Imputation for Skeleton data (DISK) for behavioral science. *Nat Methods*. 2026;23(1):236-247. doi:10.1038/s41592-025-02893-y
